# Cyclin-dependent kinase 4 regulates hypothalamic myelin integrity, implicating Olig2-associated transcriptional programs including myelin lipid pathways in mice

**DOI:** 10.64898/2026.12.07.771861

**Authors:** Nicolas Gurtner, Xavier Berney, Giovanna Ambrosini, Catherine Roger, Guy Niederhaüser, Kanishka Parashar, Jaime Lopez Alcala, Valentin Barquissau, Katharina Huber, Sebastien Chamois, Dorian V Ziegler, Hector Gallart Ayala, Julijana Ivanisevic, Sevasti Gaspari, Lluis Fajas, Sarah Geller

## Abstract

Cyclin-dependent kinase 4 (Cdk4) has non-canonical roles beyond cell-cycle control, but its brain functions remain poorly understood. In the adult hypothalamus, Cdk4 is enriched in oligodendrocyte lineage cells and contributes to myelin biology. Global and oligodendroglial lineage Cdk4 knockout mice exhibit altered myelin integrity in the median eminence despite preserved oligodendroglial cell abundance, including the densities and proportions of OPCs and mature oligodendrocytes, with a reduced proportion of myelinated axons, increased g-ratio, and reduced myelin content emerging with age. Global, but not oligodendroglial, Cdk4 knockout mice also show sex-dependent alterations in OXT/AVP-related hypothalamic functions, including water homeostasis and stress-related behaviors. These alterations are accompanied by changes in myelin-related genes expression, including reduced expression of *Ugt8a*, which encodes the enzyme required for GalCer synthesis. Lipidomics reveals selective alterations in sphingolipids, with a marked reductions in hexosylceramides (Hex1Cer), which predominantly represent GalCer in the brain. Olig2, which regulates myelin-related genes, is phosphorylated at Ser14 by Cdk4/Cyclin D3 *in vitro*. In oligodendroglia, Cdk4/6 inhibition reduced phospho-Olig2 levels, Olig2 transcriptional activity and Ugt8 expression. Consistently, phospho-deficient Olig2 mutants also reduce Olig2 transcriptional activity. Together with reduced total and phosphorylated Olig2 abundance *in vivo*, these findings support a model in which oligodendroglial Cdk4 loss alters Olig2-associated transcriptional programs, including myelin lipid pathways, contributing to impaired hypothalamic myelin integrity.

## Introduction

Cyclin-dependent kinases (Cdks) regulate the cell cycle, with Cdk4 and Cdk6 controlling the G1/S transition primarily through phosphorylation of the retinoblastoma protein (pRb) ^1^. In addition to their canonical cell-cycle functions, increasing evidence supports non-canonical roles of cyclins and Cdks in transcription, differentiation, and metabolism, including lipid metabolism, in cancer cells and peripheral tissues ^2^ ^1^ ^3^ ^4^ ^5^.

Cdk4 knockout mice (Cdk4neo/neo) develop insulin-deficient diabetes due to reduced pancreatic β-cell mass^6^. To compensate for insulin deficiency, previous studies re-expressed Cdk4 specifically in insulin-producing cells using the rat insulin promoter (RIP) in Cdk4neo/neo mice (Cdk4neo/neo RIP-R24CTg/Tg)^4^ ^7^ ^8^. These mice, referred to here as Cdk4-/-mice, remain smaller and exhibit altered energy homeostasis, compared with control littermates^7^ ^9^. Because the hypothalamus regulates homeostatic, autonomic, and endocrine functions, these phenotypes suggest altered hypothalamic function in Cdk4-/-mice.

We previously showed that hypothalamic Cdk4 regulates thermogenesis by modulating sympathetic innervation of brown adipose tissue^7^. Moreover, intracerebroventricular delivery of Cdk4/Cdk6 inhibitors, used clinically to treat specific breast cancer subtypes, inhibits pRb phosphorylation in the mediobasal hypothalamus and prevents diet-induced obesity ^8^. Despite these findings, the broader cerebral functions of Cdk4 remain poorly understood.

Cdk4/Cyclin D1 overexpression delays neurogenesis and promotes neural progenitor expansion during development ^10^, and expands adult hippocampal neural stem cells, compensating for age-related decline in neurogenesis ^11, 12^. Loss-of-function studies reveal impaired expansion of embryonic basal progenitors only upon combined deletion of Cdk4 and either Cdk2 or Cdk6 ^13^ ^14^, while deletion of Cdk6, but not Cdk4, impairs adult hippocampal progenitor proliferation ^15^.

Cdk4 has also been implicated in gliomagenesis ^16, 17^, with altered expression reported in Alzheimer’s disease ^18, 19^ and following brain injury in rats ^20^ ^21^. A non-canonical role of Cdk4/Cyclin D1 in neuronal signaling through phosphorylation of the α4 subunit of GABA_A_ receptors has been recently described ^22^.

In both healthy and diseased brain tissue, Cdk4 expression has been reported in glial cells in the cortex and hippocampus ^19^ ^21^, with additional neuronal expression associated with brain pathology ^19^. In the present study, we further show that Cdk4 expression is enriched in hypothalamic glial cells, particularly within the oligodendrocyte lineage.

Oligodendrocytes support neuronal function through axonal myelination, which enables efficient nerve impulse conduction. In rodents, myelination begins during the first postnatal week and is largely completed by approximately 2 months of age ^23–25^. Adult myelin maintenance involves the generation and maturation of oligodendrocyte precursor cells (OPCs) in the central nervous system. Under appropriate conditions, OPCs proliferate, migrate, and differentiate into mature oligodendrocytes, to generate new myelin or remyelinate axons ^27^.

Cdk2 and its associated cyclins regulate OPC cell-cycle progression in vitro ^28, 29^ ^28^ ^29, 30^. Although Cdk2 expression declines in adult OPCs ^30^, Cdk2 contributes to adult OPC renewal, with its deletion accelerating OPC differentiation and remyelination following demyelination^31^. In contrast, the role of Cdk4 to oligodendroglial biology remains poorly characterized. Dominant-negative Cdk4 expression marginally reduced primary OPC proliferation *in vitro* ^30^, whereas Cdk4 contributes to injury-induced proliferation of Olig2+ progenitors in cortex ^33^, and constitutively active Cdk4 rescues impaired oligodendrocyte generation in IRS2-deficient adult neural stem cell cultures ^34^. Adult oligodendrogenesis varies by region and is particularly rapid in the median eminence (ME), where it contributes to energy balance and leptin sensitivity^26^.

Myelination also depends on the sustained synthesis and uptake of fatty acids and lipids by oligodendrocytes. The myelin sheath is composed of 70–85% lipids and is enriched in cholesterol and sphingolipids, including sphingomyelin and galactosylceramide (GalC), a major myelin-associated hexosylceramide (Hex1Cer)^35^. While cholesterol and de novo fatty acid synthesis are critical for myelin membrane formation, galactolipids, particularly GalC, are not essential for de novo myelination but are crucial for long-term myelin stability and integrity^36^. Other sphingolipids, including hydroxylated sphingomyelin species, have also been implicated in myelin maintenance²³. Thus, oligodendrocyte dysfunction contributes to multiple neurological disorders, often in a sex- and time-dependent manner^37^.

However, the role of Cdk4 in oligodendrocyte function and central myelin biology remains unclear. While the hypothalamus is less myelinated than many other brain regions, oligodendrocytes in the adult ME myelinate axons of magnocellular neurons, including those producing oxytocin (OXT) and arginine vasopressin (AVP), which regulate physiological and behavioral functions including stress responses, social interaction, and water intake. We therefore hypothesized that Cdk4 regulates hypothalamic myelin biology and associated functions, through oligodendrocyte biology.

Here, we show that Cdk4 contributes to hypothalamic myelin integrity and is associated with altered sphingolipid composition, reduced *Ugt8a* expression and broader changes in myelin-related transcriptional programs. We further identify Cdk4-dependent phosphorylation of Olig2 at Ser14 *in vitro* and provide evidence linking Cdk4-dependent regulation of Olig2 activity to myelin-related transcriptional programs, including lipid pathways. Together, these findings identify a non-canonical role for Cdk4 in adult hypothalamic myelin biology.

## Results

### Cdk4 is enriched in oligodendrocyte lineage cells in the hypothalamus

Before investigating whether Cdk4 regulates the myelin sheath, we first assessed Cdk4 expression across hypothalamic cell types. We analysed publicly available single-cell RNA-seq data from the mouse hypothalamus (GEO: GSE87544)^38^. Cdk4 expression was enriched in glial cells and, more specifically, in oligodendrocyte lineage cells, including OPCs and oligodendrocytes at different stages of maturation (Fig. 1A). By contrast, only a small proportion of these cells expressed Cdk2 and Cdk6 relative to Cdk4 (Supplementary Data Fig. 2A).

**Figure 1:**
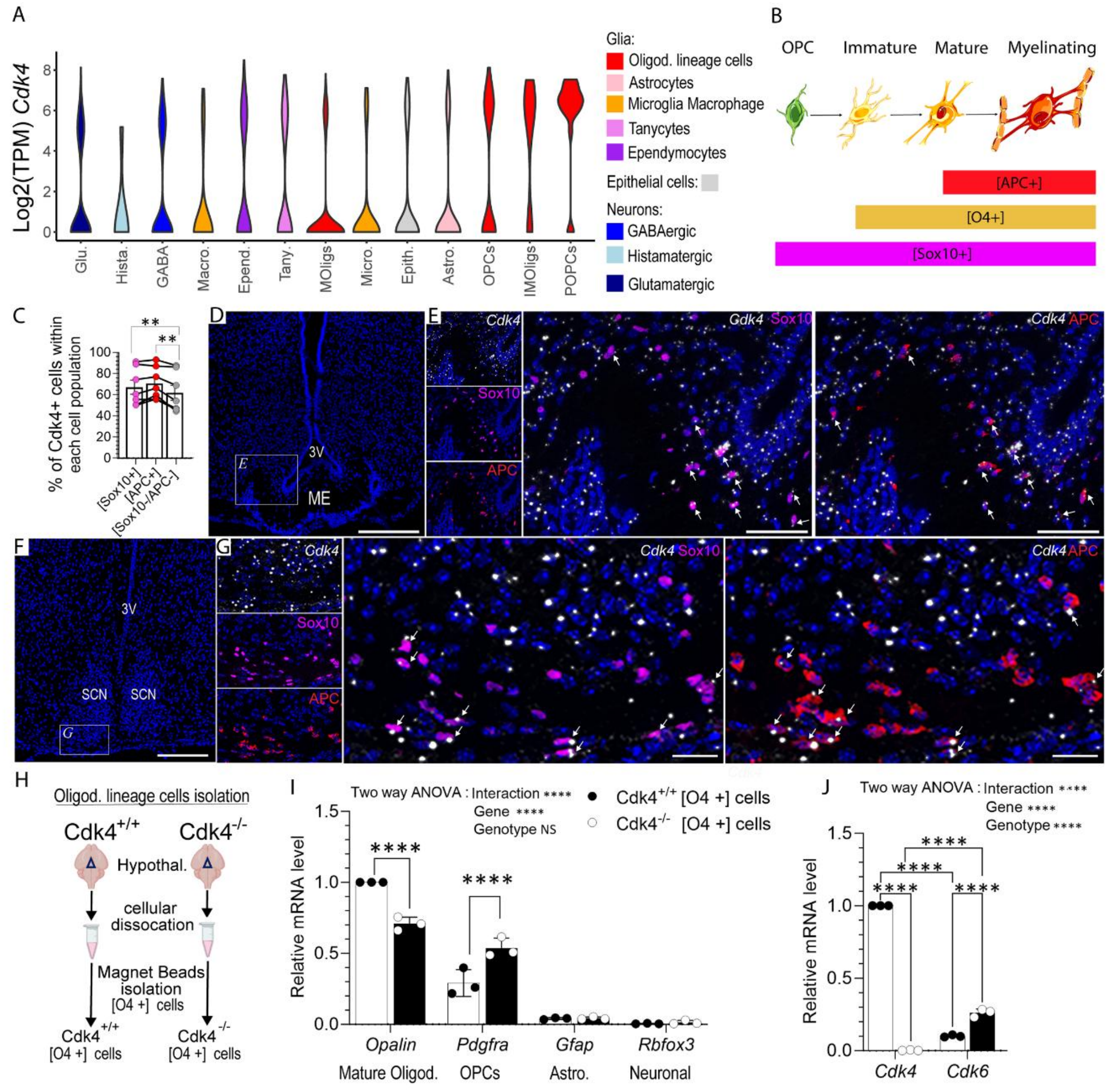
Cdk4 is enriched in oligodendrocyte lineage cells in the hypothalamus. (A) Violin plot illustrating the proportion of mouse hypothalamic cells expressing Cdk4 mRNA, using data extracted from single-cell RNA sequencing of GEO dataset GSE87544. Expression is ranked according to the median TPM of Cdk4-positive cells. (B) Schematic representation of OPC and oligodendrocyte markers at different stages of maturation. (C–G) Coronal brain sections and associated quantification illustrating the proportion of cells expressing Cdk4 mRNA (white) within the indicated cell populations, including Sox10+ oligodendrocyte lineage cells (arrows) and APC+ mature oligodendrocytes (arrows), and Sox10−/APC− cells, in the hypothalamus, specifically the mediobasal hypothalamus (ARC–ME; D–E) and the suprachiasmatic nucleus (SCN)/optic tract (F–G) (n = 7 male C57BL/6J mice). Representative images are shown as maximum-intensity projections spanning 5–6 µm. Nuclei were labelled with Hoechst (blue). (H) Schematic representation of O4+ cells isolated from the hypothalami of Cdk4+/+ and Cdk4-/-mice. (I) Expression levels of neural cell markers in O4+ hypothalamic cells from mice of both genotypes. (J) Cdk4 and Cdk6 mRNA expression levels in O4+ hypothalamic cells. Each data point (n = 3) corresponds to one independent experiment using a pool of five hypothalami per genotype. Scale bars: (D, F), 200 µm; (E, G), 50 µm. Statistical analyses: one-way repeated-measures ANOVA followed by Tukey’s multiple-comparisons test, two-way ANOVA followed by Sidak’s multiple-comparisons test. *p < 0.05; **p < 0.01; ***p < 0.001; ****p < 0.0001. Data are presented as mean ± SEM. Abbreviations: POPCs, proliferative oligodendrocyte precursor cells; Astro., astrocytes; IMOligs, immature oligodendrocytes; Epith., epithelial cells; OPCs, oligodendrocyte progenitor cells; Micro., microglia; Macro., macrophages; Glu, glutamatergic neurons; GA, GABAergic neurons; MOligs, mature oligodendrocytes; Epend., ependymocytes; Tany., tanycytes; Hista., histamine neurons; 3V, third ventricle; ME, median eminence; SCN, suprachiasmatic nucleus.

To further validate Cdk4 expression in oligodendrocyte lineage cells, we performed in situ hybridization combined with immunofluorescence using oligodendrocyte lineage markers (Fig. 1B). In hypothalamic sections, Cdk4 mRNA was detected in Sox10+ oligodendrocyte lineage cells and APC+ mature oligodendrocytes (Fig. 1C–G, Supplementary Data Fig. 2C–D). Quantification showed that Cdk4 mRNA was detected in the majority of Sox10+ and APC+ cells (Sox10+: 67.3 ± 6.6%; APC+: 70.6 ± 5.7%), but also in a substantial proportion of Sox10−/APC− cells (62 ± 7.1%). However, the proportion of Cdk4-expressing cells was significantly higher in oligodendrocyte lineage cells than in Sox10−/APC− cells (ANOVA, p = 0.0013; Fig. 1C). These data indicate that Cdk4 is broadly expressed but enriched in oligodendrocyte lineage cells in the hypothalamus, consistent with the single-cell RNA-seq dataset.

Oligodendrocyte lineage cells, identified as O4+ cells, were then isolated from hypothalami of Cdk4+/+ and Cdk4-/- mice (Fig. 1H–J; Supplementary Data Fig. 2B). Lineage markers confirmed the oligodendroglial identity of the isolated O4+ population (Fig. 1I). O4+ cells isolated from Cdk4+/+ hypothalami expressed significantly higher levels of Cdk4 mRNA than Cdk6 mRNA (Fig. 1J), as did total hypothalamic tissue (Supplementary Data Fig. 2E), supporting a prominent role for Cdk4 in these cells. Notably, Cdk6 mRNA expression was increased in O4+ cells from Cdk4-/- mice compared with Cdk4+/+ controls, suggesting a compensatory response to Cdk4 loss. O4+ cells lacking Cdk4 also showed significantly lower expression of the myelin gene Opalin and significantly higher expression of Pdgfrα (Fig. 1I), an OPC marker whose prenatal overexpression has been associated with hypomyelination^39^.

Together, these data demonstrate that Cdk4 is expressed and enriched in hypothalamic oligodendrocyte lineage cells, including OPCs and myelinating oligodendrocytes.

### Hypothalamic myelin alterations emerge in Cdk4-/- mice from 4 months of age

To investigate how Cdk4 affects the myelin sheath of hypothalamic neurons, we quantified expression of myelin-related genes and transcription factors known to regulate their expression in hypothalami from male Cdk4-/- mice aged 2 months (8–9 weeks), 4 months (12– 15 weeks), and 5–6 months (17–24 weeks). Most transcription factors involved in myelin gene regulation were significantly reduced in Cdk4-/- mice across the ages examined (Fig. 2A–C). Among myelin genes, only *Opalin* was significantly reduced at 8–9 weeks (Fig. 2A), whereas after 12 weeks, most myelin-related genes were significantly downregulated in Cdk4-/- hypothalami (Fig. 2B, C).

**Figure 2:**
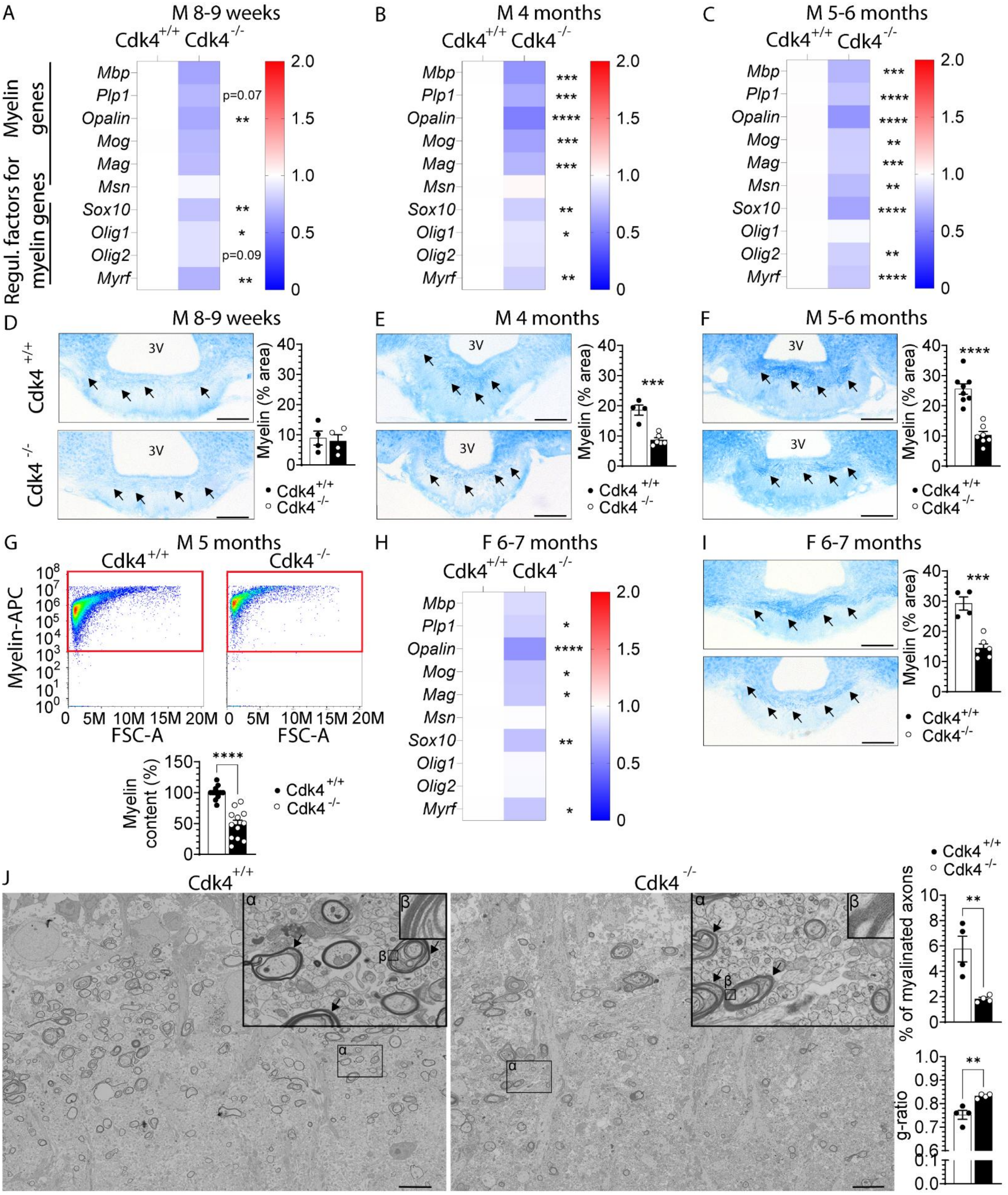
Hypothalamic myelin content and ultrastructure are altered in Cdk4-/- mice from 4 months of age onwards. (A–C, H) Heatmaps illustrating the relative expression levels of genes encoding myelin-related proteins and transcription factors involved in myelin synthesis in hypothalami from male Cdk4+/+ and Cdk4-/- mice at 8–9 weeks of age (A, n = 7 per genotype), 12–15 weeks of age (B, n = 8–9 per genotype), 17–24 weeks of age (C, n = 13 per genotype), and female mice aged 24–27 weeks (H, n = 12 per genotype). (D–F, I) Luxol Fast Blue staining and quantification of frontal brain sections from male Cdk4+/+ and Cdk4-/- mice at the level of the median eminence (ME) at 8–9 weeks of age (D, n = 4 per genotype), 13–15 weeks of age (E, n = 4–6 per genotype), 17–24 weeks of age (F, n = 7–8 per genotype), and female mice aged 24–27 weeks (I, n = 4–6 per genotype). (G) Flow cytometry analysis and quantification of myelin content in hypothalami isolated from male Cdk4+/+ and Cdk4-/- mice aged 17–21 weeks (n = 12 per genotype). Red boxes indicate the selected population used for quantification. APC fluorochrome denotes allophycocyanin used in flow cytometry experiments. Myelin content is expressed as a percentage relative to control samples processed in parallel on the same experimental day. (J) Transmission electron microscopy (TEM) showing myelin ultrastructure and quantification of the proportion of myelinated axons and g-ratio in the dorsal ME region beneath the third ventricle of male Cdk4+/+ and Cdk4-/- mice aged 15–18 weeks (n = 4 per genotype). Insets (α and β) show progressively enlarged crops of myelinated axons from the corresponding original TEM images. Arrows indicate separated myelin lamellae. Scale bars: (D–F, I), 100 µm; (J1, J2), 5 µm; insets, 1 µm. Statistical analyses: unpaired t-tests or Mann–Whitney tests, as appropriate. *p < 0.05; **p < 0.01; ***p < 0.001; ****p < 0.0001. Data are presented as mean ± SEM.

We next assessed myelin content in the median eminence (ME) using Luxol Fast Blue staining in male mice aged 8 weeks to 6 months. At 8 weeks, the myelinated area of the ME was low in both genotypes (8.9 ± 2.3% vs 8.0 ± 2.1%; Fig. 2D), and no significant difference was detected between Cdk4-/- and Cdk4+/+ mice. In contrast, the myelinated area was significantly reduced in Cdk4-/- mice at 4 months (−53.23 ± 8.7%; Fig. 2E) and at 5–6 months (−59.85 ± 8.5%; Fig. 2F) compared to Cdk4+/+ mice (18.55 ± 1.6% at 4 months and 25.6 ± 1.7% at 5–6 months; Fig. 2E–F). Flow cytometry analysis of magnetically isolated hypothalamic myelin confirmed a significant reduction in total hypothalamic myelin content in male Cdk4-/- mice (−51.5 ± 6.5%; Fig. 2G).

To determine whether this phenotype was sex-specific, we performed similar analyses in female Cdk4-/- mice aged 6–7 months. Females showed comparable reductions in myelin-related genes and associated transcription factors (Fig. 2H), together with a reduction in the myelinated area of the ME (−50.4 ± 8.3%; Fig. 2I). These data indicate that ME myelin alterations are present in both male and female Cdk4-/- mice. Analysis of additional brain regions also revealed downregulation of myelin-related genes and transcription factors, together with reduced myelin content in male Cdk4-/- mice (Supplementary Data Fig. 2F–I), suggesting that Cdk4-associated molecular and myelin alterations may not be restricted to the hypothalamus.

Transmission electron microscopy and morphometric analysis of the dorsal median eminence further revealed a reduction in the proportion of myelinated axons in Cdk4-/- mice (Fig. 2J). In parallel, the g-ratio, an index of relative myelin thickness, was significantly increased (0.75 ± 0.018 vs 0.83 ± 0.004), indicating thinner myelin sheaths around the remaining myelinated axons (Fig. 2J). By contrast, the distribution of myelinated axons according to the number of separated myelin lamellae was not significantly altered (Fig. 2J, arrows; Supplementary Data Fig. 2J). Together, these findings indicate reduced axonal myelination and thinner myelin sheaths in Cdk4-/- mice.

### Reduced OXT and AVP labeling in the ME is associated with sex-dependent physiological and behavioral alterations in Cdk4-/-mice

Oligodendrocytes in the internal part of the ME myelinate the axons of magnocellular neurons, including those producing oxytocin (OXT) and arginine vasopressin (AVP). Because Cdk4-/- mice displayed reduced ME myelin content and altered myelin ultrastructure, and because myelin injury can impair axonal transport^40^, we examined OXT and AVP immunoreactivity in the ME of Cdk4-/- mice aged 4–5 months (Supplementary Data Fig. 3A, B). Myelin labeling was significantly reduced together with OXT and AVP immunoreactivity, indicating concomitant reductions in myelin and neuropeptide labeling in the ME.

To examine physiological and behavioral correlates of these alterations, we assessed water balance, stress hormone levels, anxiety- and exploration-related behaviors, and social interaction in male and female Cdk4-/- mice aged 5–6 months.

In metabolic cages, male Cdk4-/- mice consumed significantly more water and urinated less than control mice, whereas changes were less pronounced in females (Supplementary Data Fig. 3C, D). Automated home-cage phenotyping showed increased body-weight-normalized water consumption in male Cdk4-/- mice, particularly during the dark phase. In females, cumulative water intake was positively associated with body weight (Supplementary Data Fig. 3E–H).

Plasma ACTH levels were unchanged between genotypes, whereas cortisol concentrations were reduced in male Cdk4-/- mice under basal and stressful conditions, with no differences detected in females (Supplementary Data Fig. 4A, B).

Behavioral analyses revealed sex-dependent differences, with increased exploratory readouts in males and reduced exploratory readouts in females (Supplementary Data Fig. 4C-F). In the social interaction test, male Cdk4-/- mice spent significantly less time with the juvenile conspecific, suggesting reduced social interaction, whereas no differences were observed in females (Supplementary Data Fig. 4G, H).

Novelty-feeding paradigms showed additional sex-dependent exploratory differences, whereas latency to enter the center was unchanged in both sexes (Supplementary Data Fig. 4I–L).

Together, these data reveal sex-dependent alterations in water balance, stress-related, exploratory, and social readouts in Cdk4-/- mice, concomitant with reduced OXT and AVP immunoreactivity in the ME and decreased hypothalamic myelin content.

### Single-cell RNA-seq reveals altered gene expression in oligodendrocyte lineage cells in the hypothalami of Cdk4-/-mice

Because energy excess increases myelin content and oligodendrocyte density, whereas energy deficit reduces oligodendrocyte production and leads to local hypomyelination, peripheral metabolic alterations could contribute to myelin loss in Cdk4-/- mice. However, although male Cdk4-/- mice exhibited reduced fat mass; circulating NEFA, cholesterol, glycerol, and triglycerides were unchanged or increased (Supplementary Data Fig. 1H-J) and therefore could not readily account for the hypothalamic myelin deficit.

To investigate the cellular basis of the myelin phenotype, we performed single-cell RNA-seq on hypothalami from 5-month-old male mice of both genotypes. Males were used to avoid potential confounding effects of the female oestrous cycle. The 41 identified clusters were assigned to 19 cell types (Fig. 3A; Supplementary Data Fig. 5A, B). Pseudobulk analysis revealed the most prominent transcriptional alterations in oligodendrocytes, endothelial cells, and immune cells, with more limited changes in OPCs. We therefore focused on oligodendrocytes and OPCs (Fig. 3; Supplementary Data Fig. 5).

**Figure 3:**
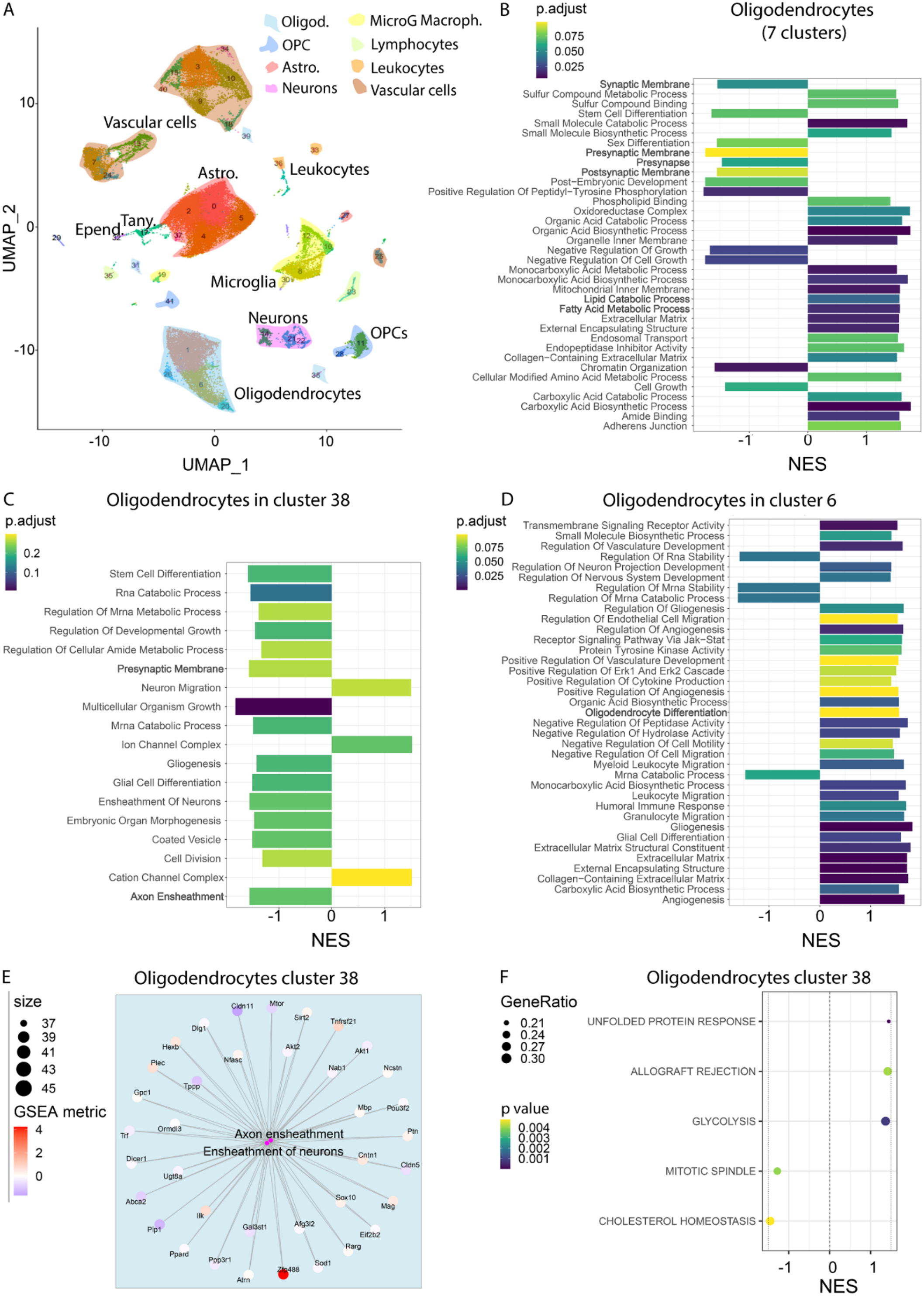
Single-cell RNA sequencing reveals altered gene expression in hypothalamic oligodendrocytes from Cdk4-/-mice. (A) Uniform Manifold Approximation and Projection (UMAP) map illustrating the assignment of clusters of hypothalamic cells from Cdk4+/+ and Cdk4-/- mice (cluster resolution = 1). (B–D) Significantly enriched gene sets in hypothalamic oligodendrocytes (B, FDR 10%, pooled from 7 clusters), oligodendrocytes from cluster 38 (C, FDR 30%), and oligodendrocytes from cluster 6 (D, FDR 10%). (E) Bar plot illustrating the enrichment of the Gene Ontology (GO) terms *axon ensheathment* and *ensheathment of neurons* in cluster 38. (F) Enrichment analysis of differentially expressed Hallmark gene sets in oligodendrocytes from cluster 38 (FDR 30%). Abbreviations: GSEA, Gene Set Enrichment Analysis; NES, normalized enrichment score.

The oligodendrocyte population comprised seven subclusters (Supplementary Data Fig. 5A). Of 15,196 detected genes, 316 were differentially expressed between Cdk4+/+ and Cdk4-/- oligodendrocytes (Supplementary Data Fig. 5C). Gene Set Enrichment Analysis (GSEA) revealed downregulation of synaptic membrane-related GO (Gene Ontology) terms in Cdk4-/- oligodendrocytes (Fig. 3B; Supplementary Data Fig. 5D), suggesting altered oligodendrocyte contributions to neuronal communication in the absence of Cdk4. GO terms related to lipid catabolism and metabolism were upregulated (Fig. 3B; Supplementary Data Fig. 5E), indicating altered lipid metabolic programs in oligodendrocytes in Cdk4-/- mice.

Among the seven subclusters, cluster 38 showed high myelin basic protein (Mbp) expression, consistent with a population enriched in highly myelinating oligodendrocytes, together with high Cdk4 expression (Supplementary Data Fig. 5F). Cluster 6 showed lower Cdk4 and moderate Mbp expression, suggesting a less mature population. In cluster 38, GSEA showed downregulation of synaptic membrane-related GO terms, consistent with the overall oligodendrocyte population, and axon ensheathment (Fig. 3C). Several genes contributing to axon ensheathment, including *Sox10, Plp1, Mbp,* and *Mag*, showed trends toward decreased expression (Fig. 3E), consistent with their previously observed downregulation in Cdk4-/- hypothalami. Although the false discovery rate was relatively high (30%), these findings are consistent with a contribution of oligodendrocyte transcriptional alterations to the myelin phenotype. Cluster 38 also showed downregulation of cholesterol homeostasis (Fig. 3F), consistent with altered oligodendrocyte lipid homeostasis. Cluster 6 instead showed upregulation of oligodendrocyte differentiation (Fig. 3D), potentially reflecting a compensatory response.

The OPC population comprised three subclusters, with 207 differentially expressed genes between Cdk4+/+ and Cdk4-/- OPCs (Supplementary Data Fig. 5G). KEGG pathway analysis showed downregulation of cell-cycle pathways and upregulation of pathways related to cellular metabolism and neurodegeneration (Supplementary Data Fig. 5H).

Together, these data indicate that Cdk4 loss is associated with altered transcriptional programs in hypothalamic oligodendrocyte lineage cells, particularly in pathways related to lipid metabolism and axon ensheathment, supporting the hypothesis that these transcriptional alterations contribute to the hypothalamic myelin phenotype.

### Oligodendroglial cell populations are not substantially altered in Cdk4-/- hypothalami -/-

To determine whether the myelin phenotype was associated with alterations in oligodendroglial cell populations, we next examined oligodendroglial lineage markers and cell abundance in Cdk4+/+ and Cdk4-/- mice. Expression of genes associated with OPC identity did not differ significantly between genotypes (Fig. 4A; Supplementary Data Fig. 6A). Among genes associated with differentiation, only the repressor genes Bmp4 and Gpr17 were significantly downregulated at all ages examined (Fig. 4A; Supplementary Data Fig. 6A), potentially suggesting increased differentiation.

**Figure 4:**
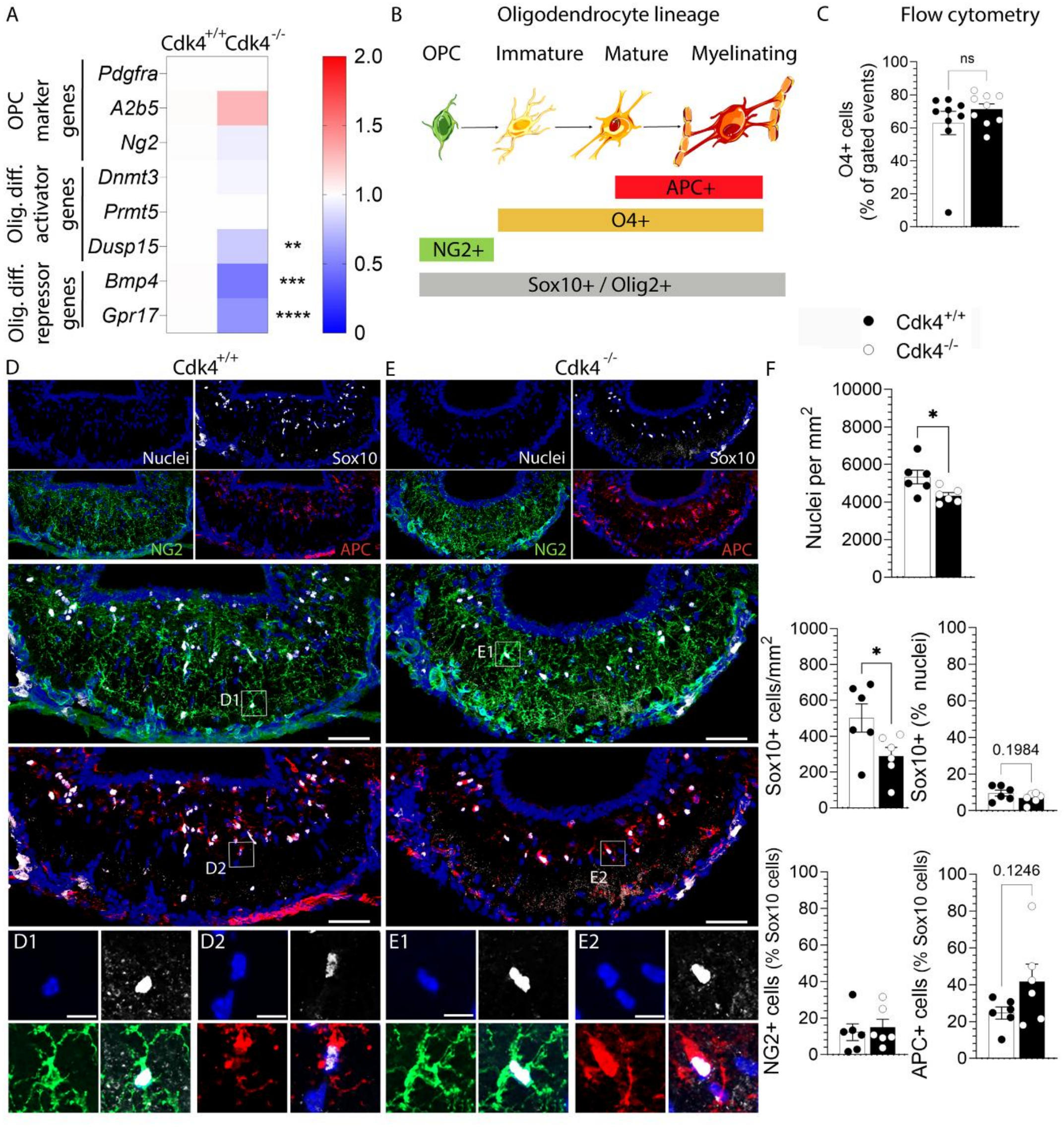
Oligodendrocyte cell abundance is preserved in the hypothalami of Cdk4-/-mice. (A) Heatmaps illustrating the relative expression levels of genes encoding oligodendrocyte progenitor markers and differentiation factors in hypothalami from male Cdk4+/+ and Cdk4-/- mice aged 17–24 weeks (n = 13 per genotype). (B) Schematic representation of OPC and oligodendrocyte markers at different stages of maturation. (C) Flow cytometry analysis and quantification of O4+ cells (% of gated events after debris exclusion) in hypothalami from male Cdk4+/+ and Cdk4-/- mice aged 17–21 weeks (n = 9 per genotype). (D–F) Representative immunofluorescence images and quantification of nuclear density (nuclei/mm²), Sox10+ cell density (cell/mm^2^), the percentage of Sox10+ cells relative to total nuclei, and the proportions of Sox10+ cells that are NG2+ cells or APC+ cells (adenomatous polyposis coli) in the median eminence of male Cdk4+/+ (D) and Cdk4-/-(E) mice aged 14–18 weeks (n = 6 per genotype). Boxes indicate representative regions shown as enlarged views in D1, D2, E1, and E2. Scale bars: (D–E), 50 µm; (D1, D2, E1, E2), 10 µm. Statistical analyses: unpaired t-tests or Mann–Whitney tests. *p < 0.05; **p < 0.01; ***p < 0.001; ****p < 0.0001. Data are presented as mean ± SEM.

Flow cytometry analysis of O4+ cells revealed no difference between genotypes in the whole hypothalamus or other brain areas (Fig. 4C, Supplementary Data Fig. 6B-F), indicating that the overall abundance of immature-to-mature oligodendrocytes (Fig. 4B) was not detectably altered.

Given the continuous production of oligodendrocytes in the adult median eminence^20^, we next quantified NG2+ OPCs, APC+ mature oligodendrocytes and Sox10+ oligodendrocyte lineage cells in this region (Fig. 4D–F). The densities of NG2+/Sox10+ OPCs and APC+/Sox10+ mature oligodendrocytes were unchanged between genotypes (Supplementary Data Fig. 6G). Sox10+ cell density was reduced in parallel with total nuclear density, but no difference was observed when Sox10+ cells were normalized to total nuclei (Fig. 4F), suggesting that the decrease in Sox10+ cell density reflects an overall reduction in cellularity, rather than an oligodendroglial lineage-specific defect. The proportions of NG2+/Sox10+ and APC+/Sox10+ cells were also unchanged (Fig. 4F).

Together, these results, consistent with the transcriptomic analyses, indicate that oligodendroglial cell populations are not substantially altered in Cdk4-/- mice, suggesting the involvement of other mechanisms in the observed myelin defects.

### Hypothalamic sphingolipid composition is altered in Cdk4-/-mice

As an alternative explanation for the hypothalamic myelin deficit, we investigated whether hypothalamic lipid composition was altered in Cdk4+/+ and Cdk4-/-mice. Lipidomic analyses were performed on hypothalamic extracts from 4–5-month-old male mice (Fig. 5; Supplementary Data Fig. 6H).

**Figure 5:**
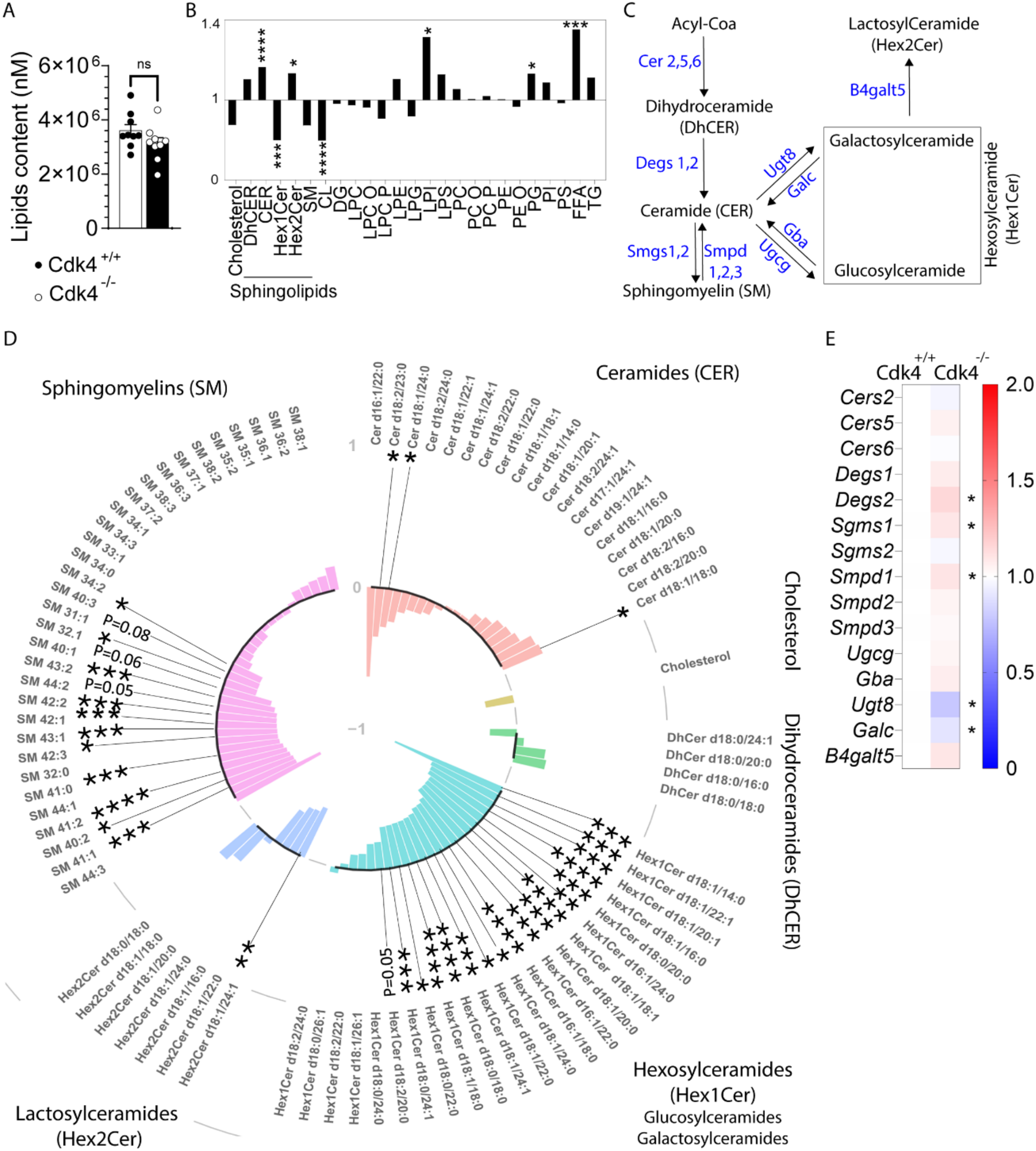
Sphingolipid synthesis is altered in Cdk4-/-mice. (A) Total lipid content in hypothalami from male Cdk4+/+ and Cdk4-/- mice aged 19–21 weeks (n = 9 per genotype). (B) Fold change in the proportion of lipid subclasses (normalized to total lipid content) in hypothalami from Cdk4-/- mice relative to Cdk4+/+ mice (adjusted p values). (C) Schematic representation of the sphingolipid synthesis pathway. (D) Circular bar plot organized by lipid class, highlighting lipid species with significantly lower or higher levels in hypothalami from Cdk4-/- mice than in Cdk4+/+ mice (Cdk4-/-vs Cdk4+/+, adjusted p values). Bars represent fold changes in lipid species proportions normalized to total lipid content. (E) Heatmaps illustrating the relative expression levels of genes involved in sphingolipid metabolism in hypothalami from male Cdk4+/+ and Cdk4-/- mice aged 17–24 weeks (n = 7 per genotype). Statistical analyses: unpaired t-tests or Mann–Whitney tests. *p < 0.05; **p < 0.01; ***p < 0.001; ****p < 0.0001.

Although total lipid content did not differ between genotypes (Fig. 5A), lipidomic analysis revealed alterations in sphingolipids, free fatty acids (FFAs), and selected phospholipid classes (Fig. 5B). Lipid ontology analysis further highlighted enrichment of negatively charged lipid classes and membrane-associated components (Supplementary Data Fig. 6H). Because myelination depends on fatty acid synthesis and uptake, the increase in FFAs alone could not explain the reduction in myelin observed in Cdk4-/- hypothalami.

Because myelin is particularly enriched in cholesterol and sphingolipids, we next focused on these lipid classes. Cholesterol levels were unchanged (Fig. 5B). Individual sphingolipid species were then examined (Fig. 5C–D).

At the class level, ceramides (Cer) and lactosylceramide (Hex2Cer) were increased in Cdk4-/- hypothalami (Fig. 5B). However, species-level analyses revealed distinct patterns within each subclass. Cer species showed heterogeneous changes, with significant increases restricted to selected species, whereas Hex2Cer species were largely preserved (Fig. 5D).

In contrast, sphingomyelin (SM) species were broadly reduced, and most hexosylceramide species (Hex1Cer) were markedly decreased (Fig. 5D). Hex1Cer species include both galactosylceramide (GalC) and glucosylceramide. GalC is the predominant HexCer species in the brain and a major lipid constituent of myelin. The reduction in Hex1Cer spanned a broad range of acyl chain lengths.

The concomitant accumulation of selected Cer species and the reduction in Hex1Cer species suggested altered ceramide utilization in Cdk4-/- hypothalami and prompted us to examine the expression of genes involved in sphingolipid metabolism (Fig. 5C, E).

Among these genes, only *Ugt8a*, encoding the galactosyltransferase required for GalC synthesis, was consistently downregulated in male Cdk4-/- mice at 4 and 5–6 months of age, as well as in female Cdk4-/- mice aged 6–7 months (Fig. 5E; Supplementary Data Fig. 6I).

Together, these data indicate that Cdk4 deficiency alters hypothalamic sphingolipid composition, including reduced SM and Hex1Cer species together with decreased *Ugt8a* expression. These findings are consistent with the downregulation of the oligodendrocyte GO term axon ensheathment identified by single-cell RNA-seq, which includes *Ugt8a* (Fig. 3E), and may contribute to the hypothalamic myelin phenotype.

### Oligodendroglial lineage deletion of Cdk4 reduces hypothalamic myelin content and Ugt8a expression

To determine the specific contribution of oligodendroglial Cdk4 to myelin regulation, we generated two complementary conditional models using the constitutive Olig2-Cre driver: (i) a conditional knockout model without reporter (Cdk4flox/flox; Olig2-Cre+/- and Cdk4flox/flox; Olig2-Cre-/-, hereafter referred to as Cdk4OligKO), and (ii) a reporter model (Cdk4+/+; Olig2-Cre+/-; tdTomatoflox/flox and Cdk4flox/flox; Olig2-Cre+/-; tdTomatoflox/flox, hereafter referred to as Cdk4OligKOTomato).

The Olig2-Cre knock-in allele itself did not visibly alter hypothalamic Olig2 or Cdk4 protein levels (Supplementary Data Fig. 7A). Male and female Cdk4OligKO and Cdk4OligKOTomato mice showed no differences in body weight from littermate controls (Supplementary Data Fig. 7B–C), and PCR analysis confirmed recombination of the floxed Cdk4 allele in hypothalamus and brain tissue (Supplementary Data Fig. 7D).

In the reporter model, approximately 72% of Olig2+ cells were Tomato+, indicating efficient recombination within the oligodendroglial lineage. Approximately 62% of Tomato+ cells were Olig2 immunoreactive (Supplementary Data Fig. 7F), while approximately 7% were NeuN+ and NeuN+ cell density was unchanged between control and conditional Cdk4 knockout mice (Supplementary Data Fig. 7G), indicating limited neuronal recombination without detectable changes in neuronal abundance.

Cdk4 expression was significantly reduced in Cdk4OligKO hypothalami of both sexes, whereas Cdk6 expression was increased (Supplementary Data Fig. 7E), suggesting compensatory upregulation, as also observed in the global Cdk4-/- model. At the cellular level, the proportion of Cdk4-expressing Olig2+/Sox10+ cells was markedly reduced in both conditional models (Fig. 6A–C), confirming efficient deletion in the targeted oligodendroglial lineage.

**Figure 6:**
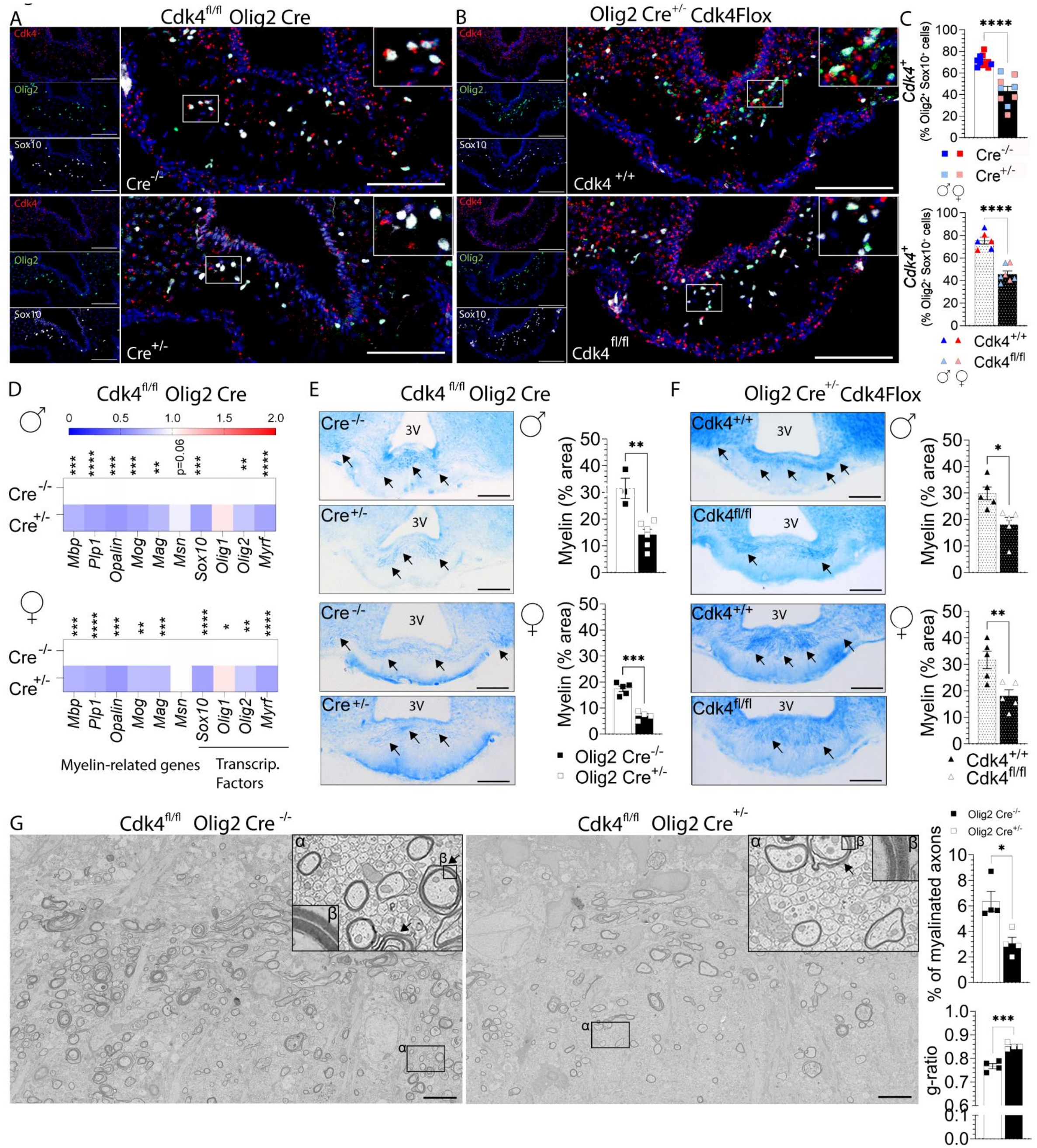
Deletion of Cdk4 in oligodendroglial lineage cells induces myelin deficits in the hypothalamus. (A–C) Coronal brain sections (A-B) and corresponding quantification (C) of the proportion of Olig2+/Sox10+ cells expressing Cdk4 mRNA in the mediobasal hypothalamus (ARC–ME) of Cdk4flox/flox; Olig2-Cre-/-and Cdk4flox/flox; Olig2-Cre+/− mice (A, 15 weeks, n = 4–6 per sex and genotype) and Cdk4+/+; Olig2-Cre+/−; tdTomatoflox/flox and Cdk4flox/flox; Olig2-Cre+/−; tdTomatoflox/flox mice (B, 15–17 weeks, n = 3–4 per sex and genotype Boxes indicate representative regions shown as enlarged views. Representative images are shown as maximum-intensity projections spanning 6 µm. Nuclei are labelled with Hoechst (blue). (D) Heatmaps showing relative expression of myelin-related genes and transcription factors regulating myelin synthesis in hypothalami from male (top, 16 weeks, n = 7 per genotype) and female (bottom, 13–15 weeks, n = 7–8 per genotype) Cdk4flox/flox; Olig2-Cre-/-and Cdk4flox/flox; Olig2-Cre+/− mice. (E-F) Luxol Fast Blue staining and quantification of myelin content in frontal brain sections from Cdk4flox/flox; Olig2-Cre-/-and Cdk4flox/flox; Olig2-Cre+/− mice (15 weeks, n = 3–6 per sex and genotype) and from Cdk4+/+; Olig2-Cre+/−; tdTomatoflox/flox and Cdk4flox/flox; Olig2-Cre+/−; tdTomatoflox/flox mice (15–17 weeks, n = 5 per sex and genotype) at the level of the median eminence (ME). (G) Transmission electron microscopy (TEM) showing myelin ultrastructure and quantification of the proportion of myelinated axons and g-ratio in the dorsal ME of male Cdk4flox/flox; Olig2-Cre-/-and Cdk4flox/flox; Olig2-Cre+/− mice (17 weeks, n = 4 per genotype). Insets (α and β) show progressively enlarged crops of myelinated axons from the corresponding original TEM images. Arrows indicate separated myelin lamellae. Scale bars: (A-B), 100 µm; (G), 5 µm. Statistical analyses: unpaired t-tests or Mann–Whitney tests. *p < 0.05; **p < 0.01; ***p < 0.001; ****p < 0.0001. Data are presented as mean ± SEM.

Myelin-related genes and transcription factors were broadly downregulated in male and female Cdk4OligKO hypothalami (Fig. 6D) and in brain regions excluding the hypothalamus (Supplementary Data Fig. 7H–I).

Luxol Fast Blue staining showed a significant reduction in ME myelin content in male and female Cdk4OligKO mice (Fig. 6E; −54.9 ± 12.0% in males and −59.5 ± 7.8% in females at 4 months of age). Similar reductions were observed in Cdk4OligKOTomato mice (Fig. 6F; −39.4 ± 12.2% and −42.9 ± 12.7%, respectively), confirming the phenotype across conditional models.

Transmission electron microscopy further revealed a reduced proportion of myelinated axons and an increased g-ratio in Cdk4OligKO mice, with an increase in g-ratio values (0.76 ± 0.01 vs 0.85 ± 0.006), indicating thinner myelin sheaths (Fig. 6F–G). The distribution of myelinated axons according to the number of separated myelin lamellae was unchanged (Supplementary Data Fig. 7J), consistent with the global Cdk4-/-phenotype.

We next examined oligodendroglial lineage markers and cell abundance (Fig. 7A–E; Supplementary Data Fig. 7K–M). Cdk4OligKO mice of both sexes showed reduced expression of two OPC markers (Fig. 7A), together with decreased expression of the differentiation repressor gene Gpr17 (Fig. 7A). We next assessed oligodendroglial cell abundance. Total nuclear density was unchanged in both conditional models. Olig2+ cell density was also unchanged (Supplementary Data Fig. 7K), as were Sox10+ and Tomato+ cell densities in the respective conditional models (Fig. 7B–E). The proportions of NG2+ and APC+ cells within the Sox10+ or Tomato+ populations were unchanged, as were the densities of NG2+/Sox10+, APC+/Sox10+, NG2+/Tomato+, and APC+/Tomato+ cells (Fig. 7B–E; Supplementary Data Fig. 7L–M). Thus, these analyses indicate preserved oligodendroglial lineage abundance, including the densities and relative proportions of OPCs and mature oligodendrocytes.

**Figure 7:**
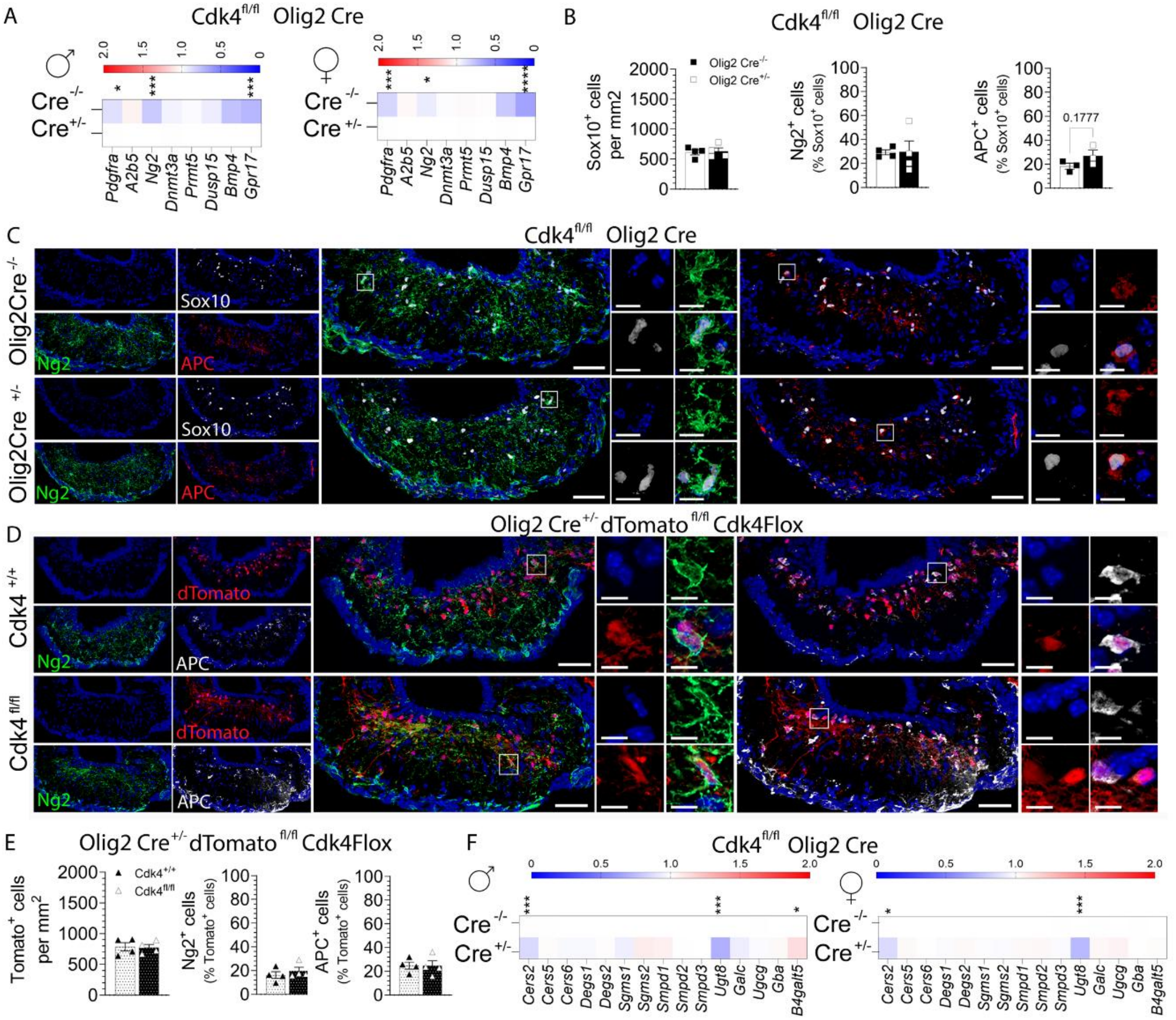
Deletion of Cdk4 in oligodendroglial lineage cells reduces expression of a galactosylceramide synthesis enzyme without detectable alteration of oligodendroglial cell abundance in the hypothalamus. (A) Heatmaps showing relative expression levels of genes associated with oligodendrocyte progenitors and differentiation in hypothalami from male (16 weeks, n = 7 per genotype) and female (13–15 weeks, n = 7–8 per genotype) Cdk4flox/flox; Olig2-Cre-/-and Cdk4flox/flox; Olig2-Cre+/− mice. (B-E) Immunofluorescence images (C-D) and quantification (B-E) of Sox10+ or Tomato+ oligodendroglial cell density (B and E, respectively), including the proportion of NG2+ and APC+ cells among Sox10+ or Tomato+ populations in the ME of male Cdk4flox/flox; Olig2-Cre-/-and Cdk4flox/flox; Olig2-Cre+/− mice (B-C, 15–17 weeks, n = 3–4 per genotype) and Cdk4+/+; Olig2-Cre+/−; tdTomatoflox/flox and Cdk4flox/flox; Olig2-Cre+/−; tdTomatoflox/flox mice (D-E, 15–17 weeks, n = 4 per genotype). Boxes indicate representative regions shown as enlarged views. (F) Heatmaps showing relative expression levels of genes involved in sphingolipid metabolism in hypothalami from male (16 weeks, n = 7 per genotype) and female (13–15 weeks, n = 7–8 per genotype) Cdk4flox/flox; Olig2-Cre-/-and Cdk4flox/flox; Olig2-Cre+/− mice. Scale bars: (C–D), 50 µm; enlarged views, 10 µm. Statistical analyses: unpaired t-tests or Mann–Whitney tests. *p < 0.05; **p < 0.01; ***p < 0.001; ****p < 0.0001. Data are presented as mean ± SEM.

Among sphingolipid-related genes, *Ugt8a* was markedly reduced in Cdk4OligKO hypothalami (Fig. 7F) and in brain regions excluding the hypothalamus in both conditional models (Supplementary Data Fig. 7H–I), consistent with the global Cdk4-/- model.

Plasma ACTH and cortisol levels did not differ between genotypes in either sex (Supplementary Data Fig. 7N), and water intake and urination patterns were unchanged (Supplementary Data Fig. 7O), indicating no detectable systemic alterations in the conditional models.

Together, these data demonstrate that oligodendroglial lineage deletion of Cdk4 leads to impaired hypothalamic myelin integrity associated with reduced *Ugt8a* expression, without detectable changes in oligodendroglial lineage abundance, the densities or relative proportions of OPCs and mature oligodendrocytes or systemic physiology.

### Cdk4 phosphorylates Olig2 and modulates its transcriptional activity in oligodendrocytes

Finally, we investigated how Cdk4 might regulate *Ugt8a* expression and GalC-related lipid synthesis. *Ugt8a* is transcriptionally regulated by Olig2^41^ (Fig. 8A), and phosphorylation of Olig2 has been reported to modulate its transcriptional activity^42^ ^43^. Because Cdk4/Cyclin D complexes preferentially phosphorylate serine residues followed by proline within SPxP consensus motifs, we tested whether Olig2 could serve as a substrate. In vitro kinase assays showed that Cdk4/Cyclin D3 phosphorylated Olig2 at Ser14 (Fig. 8B-C).

**Figure 8:**
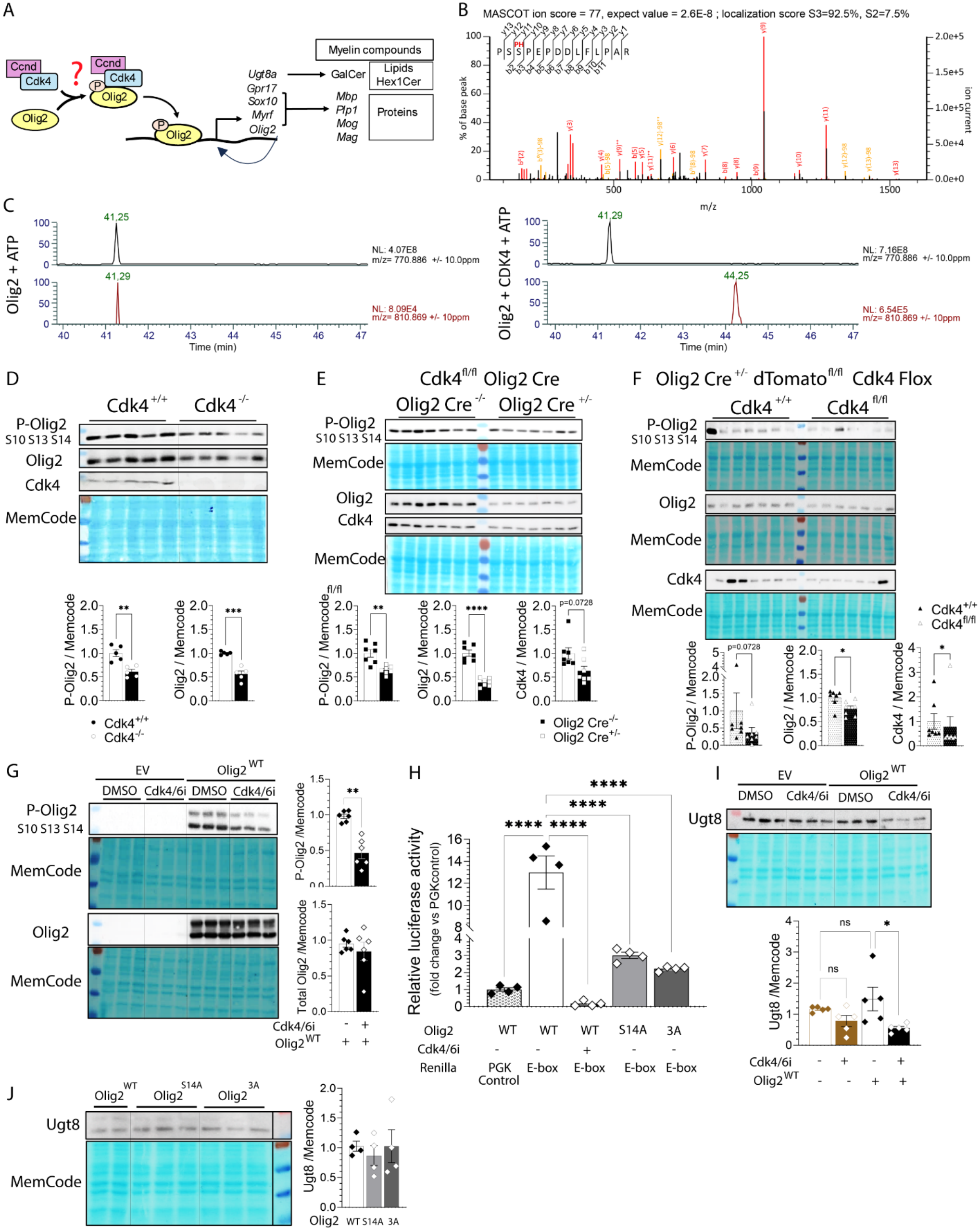
Cdk4 regulates Olig2 phosphorylation and transcriptional activity in oligodendrocytes. (A) Schematic representation of the proposed mechanism linking Cdk4 activity to Olig2 phosphorylation and regulation of Ugt8 expression and other myelin-related genes. (B) Representative MS/MS spectrum identifying Olig2 phosphorylation at Ser14 following incubation with Cdk4/Cyclin D3. (C) Extracted ion chromatograms of unmodified (black) and phosphorylated (red) Olig2 peptides under control and Cdk4/Cyclin D3 conditions. Peaks at 41.2 and 44.2 min were integrated for quantification. (D–F) Western blot analysis and quantification of phospho-Olig2 (Ser10/13/14), total Olig2, and Cdk4 in hypothalami from Cdk4+/+ and Cdk4-/- mice (D, males, 15–16 weeks, n = 5 per genotype), Cdk4flox/flox; Olig2-Cre-/-and Cdk4flox/flox; Olig2-Cre+/− mice (Cdk4OligKO, E, males, 15–19 weeks, n = 7 per genotype), and Cdk4+/+; Olig2-Cre+/−; tdTomatoflox/flox and Cdk4flox/flox; Olig2-Cre+/−; tdTomatoflox/flox mice (Cdk4OligKOTomato, F, males, 12–15 weeks, n = 7 per genotype). (D) Membranes were sequentially probed for phospho-Olig2, stripped and reprobed for total Olig2, and finally reprobed for Cdk4. (E) Cdk4 was detected after probing for total Olig2. (G) Western blot analysis of phospho-Olig2 and total Olig2 in oligodendrocyte cultures expressing Olig2WT, with or without Cdk4/6 inhibitor (abemaciclib) treatment (N = 6). (H) E-box-driven Renilla luciferase activity in oligodendrocyte cultures expressing Olig2WT or phosphorylation-deficient mutants (Olig2-S14A, Olig2-3A), with or without Cdk4/6 inhibition (N = 4). A PGK-driven Renilla reporter was used as a control. (I–J) Western blot analysis of Ugt8 protein levels in oligodendrocyte cultures expressing Olig2WT with or without Cdk4/6 inhibition (I, N = 5) or expressing phosphorylation-deficient mutants (J, N = 4). MemCode staining was used as a loading control. Statistical analyses: unpaired t-test, Mann–Whitney test, or one-way ANOVA with Sidak’s post hoc test. **p < 0.01; ***p < 0.001; ****p < 0.0001. Data are presented as mean ± SEM.

To assess the *in vivo* relevance of this mechanism, we analyzed Olig2 phosphorylation and total Olig2 protein levels in hypothalamus and brain tissue excluding the hypothalamus from three models: Cdk4-/-, Cdk4OligKO, and Cdk4OligKOTomato mice. In hypothalamus, western blot analysis revealed a significant decrease in phospho-Olig2 (Ser10/13/14) in Cdk4-/- and Cdk4OligKO mice, and a trend towards reduction in Cdk4OligKOTomato mice, accompanied by a significant decrease in total Olig2 in all three models (Fig. 8D–F and Supplementary Data Fig. 8A–B). In brain tissue excluding the hypothalamus, phospho-Olig2 tended to decrease in Cdk4OligKO and Cdk4OligKOTomato mice, while total Olig2 was significantly reduced (Supplementary Data Fig. 8A–B).

To investigate whether the reduction in phospho-Olig2 observed in vivo also reflects Cdk4-dependent regulation of its phosphorylation rather than solely reduced total Olig2 abundance, we used a mouse oligodendroglial cell model lacking detectable endogenous Olig2 and transfected cells with wild-type Olig2 (Olig2WT), phosphorylation-deficient mutants (Olig2S14A and Olig23A [S10A/S13A/S14A]), or empty vector (EV) (Supplementary Data Fig. 8C). Endogenous Cdk4 was detected under all conditions, whereas total Olig2 was restricted to Olig2-transfected cells and phospho-Olig2 (Ser10/13/14) to Olig2WT-transfected cells. Cdk4/6 inhibition with abemaciclib significantly reduced phospho-Olig2 without significantly affecting total Olig2 across replicates (Fig. 8G), likely reflecting the use of a transient overexpression system in which Olig2 expression is independent of its endogenous transcriptional autoregulation. Renilla luciferase assays using an E-box-driven reporter showed reduced activity following Cdk4/6 inhibition or expression of phosphorylation-deficient Olig2S14A and Olig23A mutants compared with Olig2WT (Fig. 8H). Because the E-box-driven construct showed high basal activity in this cell system, a PGK-driven Renilla reporter co-transfected with Olig2 was used as a negative control. These findings support modulation of Olig2 transcriptional output by Cdk4-dependent phosphorylation in this reporter context.

Finally, Ugt8 protein was significantly reduced following Cdk4/6 inhibition in Olig2WT-transfected cells (Fig. 8I), whereas phosphorylation-deficient mutants showed variable effects that were not statistically significant across independent experiments (Fig. 8J).

Together, these findings support a model in which Cdk4-dependent phosphorylation modulates Olig2-dependent transcriptional output and contributes to Ugt8 regulation in oligodendroglial cells (Fig. 9). The concomitant reduction in total Olig2 observed *in vivo* is expected to further contribute to alterations in Olig2-dependent transcriptional programs in Cdk4-deficient models, potentially amplifying these transcriptional effects through the established positive autoregulation of Olig2^44^.

**Figure 9:**
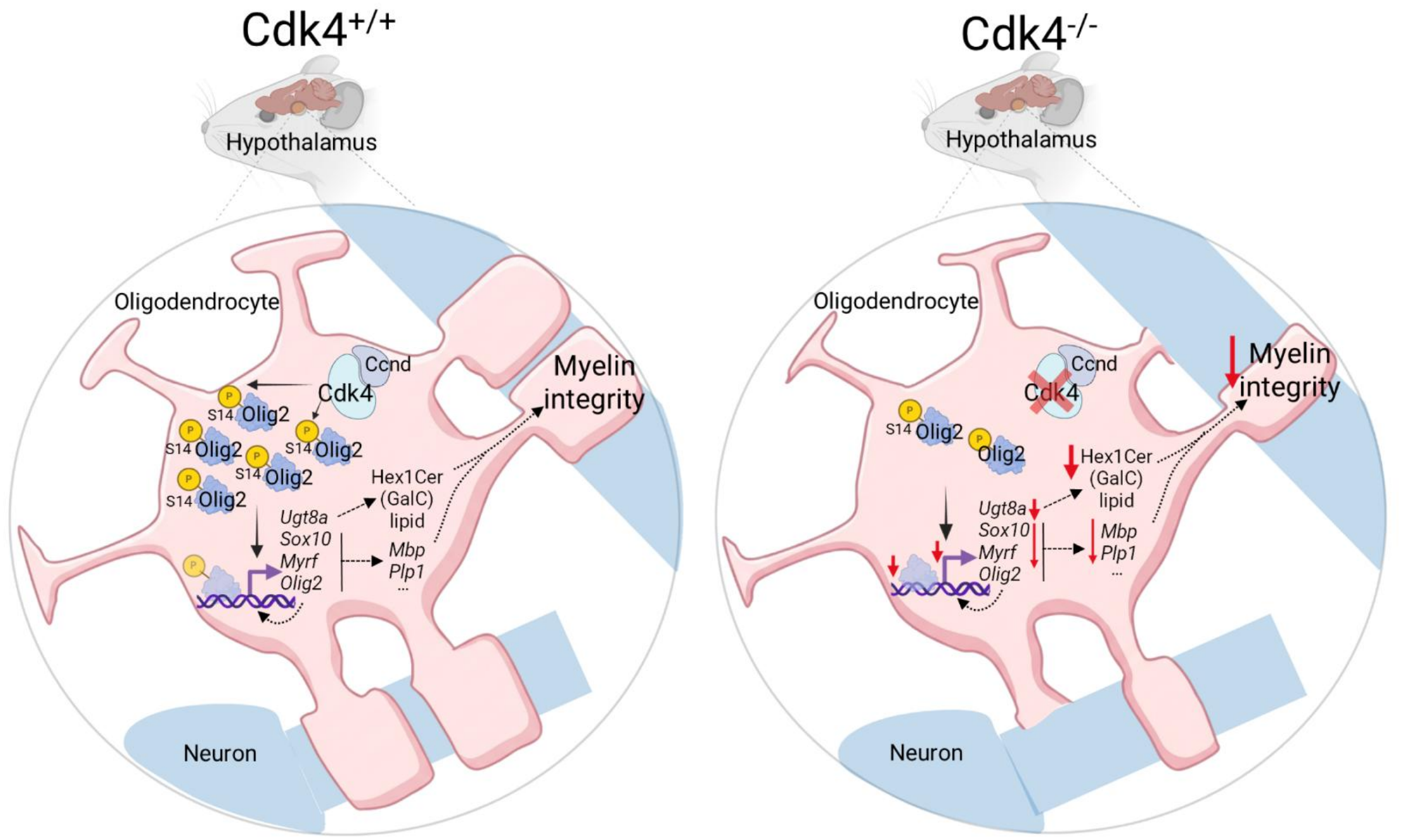
Proposed model of Cdk4-dependent regulation of hypothalamic myelin integrity. Our in vitro and in vivo findings support a model in which Cdk4 phosphorylates Olig2 at Ser14 and modulates its transcriptional activity, thereby contributing to the regulation of myelin-related transcriptional programs. These include Olig2 itself, through its established positive transcriptional autoregulation^44^, genes encoding myelin proteins (e.g. *Mbp, Plp1*), and *Ugt8a* which encodes the sole enzyme responsible for GalC synthesis^47^, with both myelin proteins and GalC playing important roles in myelin integrity ^36^ ^48^ ^51^. Cdk4 deficiency leads to reduced levels of total and phosphorylated Olig2, alterations in these transcriptional programs, and changes in myelin-related lipid composition, particularly reduced levels of Hex1Cer species, which predominantly represent GalC in the brain^45^ ^46^. These alterations are accompanied by reduced hypothalamic myelin content and impaired myelin ultrastructure. Solid arrows indicate relationships experimentally demonstrated in this study, whereas dashed arrows indicate relationships supports by previous studies.

## DISCUSSION

In this study, we identify a non-canonical role for Cdk4 in the regulation of hypothalamic myelin integrity. Previous work on Cdk4 in the brain has largely focused on its canonical function as a cell-cycle regulator in neural stem cells during development and in adult hippocampal neurogenesis^10,12,11^. More recently, Cdk4/Cyclin D1 was shown to regulate neuronal activity through phosphorylation of GABA_A receptors^22^, supporting non-canonical functions of Cdk4 in the brain.

Here, we show that Cdk4 is enriched in oligodendrocyte lineage cells in the adult hypothalamus and contributes to myelin integrity in the median eminence. Loss of Cdk4 was associated with reduced axonal myelination and thinner myelin sheaths in the remaining myelinated fibers of the ME. Notably, oligodendroglial lineage abundance was not substantially altered, and the myelin-content phenotype was not detected at 8–9 weeks but became evident from approximately 4 months of age. This temporal pattern argues against a major failure of initial myelin formation, while remaining compatible with molecular alterations arising during myelin formation that subsequently compromise long-term myelin integrity. This interpretation is particularly relevant in the ME, a specialized hypothalamic region in which adult oligodendrogenesis and myelin remodelling are unusually dynamic^26^. The relatively high g-ratio and presence of multiple separated myelin lamellae in control ME axons are consistent with the highly plastic and dynamic nature of this region^26^. Such dynamics may render ME myelin particularly sensitive to perturbations affecting its structural integrity.

At the molecular level, our data point to sphingolipid dysregulation as an important component of the phenotype. Myelin is enriched in cholesterol, sphingomyelin, and galactosylceramide (GalC)^36^, the predominant HexCer species in the brain^45^; ^46^. Whereas cholesterol levels were unchanged, sphingomyelin levels and most Hex1Cer species were reduced. This lipidomic profile was accompanied by reduced Ugt8a expression in both global and conditional Cdk4 knockout models. As Ugt8a is the only gene encoding the galactosyltransferase required for GalC synthesis ^47^, these convergent molecular changes support altered GalC-related lipid synthesis as a contributor to impaired myelin integrity in Cdk4-deficient mice.

This interpretation is consistent with CGT/Ugt8a-deficient models, in which galactolipids are required for structurally and functionally competent myelin and for long-term myelin integrity^36^ ^48^ ^49^. These models develop progressive myelin abnormalities despite preserved oligodendrocyte development, including increased g-ratio, myelin splitting, and conduction defects. However, altered GalC biosynthesis is unlikely to be the only mechanism involved. Other genes critical to myelin structure and integrity^50^ ^51^ ^52^ were also dysregulated, such as *Mbp and Plp1*, and single-cell RNA-seq identified broader alterations in oligodendrocyte transcriptional programs, including downregulation of the GO term *axon ensheathment,* to which *Ugt8a* contributes.

Reduced myelin integrity in the ME was also associated with reduced OXT and AVP immunoreactivity in myelinated axons of global Cdk4-/-mice. Because myelin composition, including GalC content, is important for axonal conduction and function^36^, these observations raise the possibility that altered myelin integrity affects axonal transport, including neuropeptide delivery, or more broadly axonal physiology in this pathway. Consistent with these neurochemical changes^53^ ^54^ ^55^, global Cdk4-/- mice displayed sex-dependent alterations in water balance, social interaction, cortisol levels, and anxiety-related behaviours. These differences may reflect the well-established sexual dimorphism of oxytocin and vasopressin systems, including differences in hormonal control, receptor distribution, and circuit organisation^56^. However, these were not reproduced in the oligodendroglial Cdk4 knockout models, indicating that myelin alterations alone are unlikely to account for the full behavioural phenotype of global Cdk4 deficiency and that additional circuit-level or systemic mechanisms likely contribute.

Although the constitutive Olig2-Cre driver may recombine in non-oligodendroglial populations, including neuronal progenitors during development^57^, neuronal recombination was limited and neuronal density was unchanged. Together with efficient targeting of Olig2+ cells, these findings support a major oligodendroglial contribution to the myelin phenotype. Importantly, our study identifies the consequences of Cdk4 deficiency in myelin biology but does not exclude additional physiological functions of Cdk4 that may be masked by compensatory mechanisms, as suggested by the increases in Cdk6 expression in isolated oligodendroglial cells from global Cdk4 KO mice and in hypothalamic tissue from global and conditional Cdk4 KO models. This was consistent with previous studies showing that combined, rather than individual deletion of Cdks alters neural progenitor dynamics ^1314^. Conversely, postnatal Schwann cell proliferation is strictly dependent on Cdk4, consistent with the lack of potential compensation by Cdk6, which is not expressed in sciatic nerves ^58^.

Mechanistically, our findings support a model in which Cdk4 modulates hypothalamic myelin-related transcriptional programs through Olig2 (Fig. 9). Olig2 is expressed throughout oligodendrocyte development in the postnatal brain^43^ and regulates transcription factors and myelin-related genes, including Sox10, Myrf, Gpr17 and Ugt8a. As a bHLH transcription factor, Olig2 acts through E-box-containing regulatory elements, and its occupancy has been identified at enhancers of myelination-related genes, including *Ugt8a/Cgt*^43,41,59^. Its transcriptional output depends on both Olig2 abundance and mechanisms regulating its activity, including phosphorylation of the Ser10/13/14 motif ^43, 42^.

Our in vitro kinase assay identified Olig2 Ser14 as a target of Cdk4/Cyclin D3. This residue lies within the N-terminal triple serine motif (Ser10/13/14), previously implicated in oligodendrocyte biology during development^60^. Phosphorylation of this motif enhances Olig2 transcriptional activity ^42, 43^ and Ser14 has been proposed as a priming site for Ser10 and Ser13 phosphorylation ^61^. Supporting the functional relevance of this mechanism, phospho-deficient Olig2 mutants (Olig2-S14A and Olig2-3A) showed reduced E-box-driven reporter activity compared with Olig2WT, while pharmacological Cdk4/6 inhibition reduced phospho-Olig2 levels and Olig2-dependent reporter activity *in vitro*. Together, these findings support Cdk4-dependent modulation of Olig2 transcriptional activity through its phosphorylation.

However, regulation of Olig2 by Cdk4 is unlikely to be restricted to phosphorylation-dependent modulation of its activity. In Cdk4−/−, Cdk4OligKO and Cdk4OligKOTomato mice, reduced phospho-Olig2 was accompanied by reduced total Olig2 protein levels, consistent with the documented positive transcriptional autoregulation of Olig2^44^. Reduced Olig2 abundance is, in turn, expected to further amplify downstream transcriptional effects *in vivo*. In contrast, Cdk4/6 inhibition reduced phospho-Olig2 and reporter activity without significantly reducing total Olig2, likely reflecting the use of a transient overexpression system in which Olig2 expression is driven independently of its endogenous transcriptional regulation. Moreover, Cdk4/6 inhibition significantly reduced Ugt8 protein in Olig2WT-transfected cells, although this effect was not fully reproduced by the phospho-deficient mutants. However, the lack of a significant increase in Ugt8 protein levels following Olig2WT overexpression relative to EV-transfected cells limits our ability to assess the specific contribution of Olig2 phosphorylation to Ugt8 regulation in this cellular model, particularly given that Ugt8 expression is also regulated by other transcription factors ^62^ ^63^. Nevertheless, our findings indicate that Cdk4 regulates both Olig2 transcriptional activity and Ugt8 expression. Thus, both phosphorylation-dependent modulation of Olig2 activity and changes in total Olig2 abundance are likely to contribute to the transcriptional alterations associated with impaired myelin integrity observed *in vivo.* Interestingly, the fact that Cdk4 deficiency impairs hypothalamic myelin integrity while axonal myelination is preserved in adult sciatic nerves ^58^, is consistent with the absence of Olig2 expression in Schwann cells, in contrast to oligodendrocytes^58, 64^, suggesting a specific role for Cdk4-Olig2 signaling in central myelin biology.

Myelin lipid alterations occur in neurodegenerative and demyelinating disorders^65^ ^66^, and hypothalamic alterations have been reported in inflammatory demyelinating conditions^67^. Whether oligodendroglial Cdk4-dependent pathways contribute to these conditions remains to be determined.

## Conclusion

Our findings identify a non-canonical role for Cdk4 in hypothalamic myelin biology. Global and oligodendroglial Cdk4 deficiency converge on alterations in myelin iintegrity and myelin-related transcriptional programs, including reduced expression of Ugt8a, which encodes the GalC-synthesizing enzyme. Consistently, global Cdk4 knockout mice reveal selective alterations in myelin-related sphingolipids, particularly a reduction in Hex1Cer species, which predominantly GalC in the brain. Mechanistic studies demonstrate direct Cdk4-meditaed Olig2 phosphorylation at Ser14 and support Cdk4-dependent regulation of Olig2 transcriptional activity through its phosphorylation, as well as Cdk4-dependent regulation of Ugt8 protein levels in oligodendroglia cultures. The concomitant reduction in total and phosphorylated Olig2 levels *in vivo* is consistent with the established positive transcriptional autoregulation of Olig2. Together, these findings support a model in which Cdk4 deficiency reduces sOlig2 phosphorylation and abundance, thereby altering Olig2 associated transcriptional programs, including myelin lipid pathways, contributing to impaired hypothalamic myelin integrity (Fig. 9). Our findings open new avenue for investigating the contribution of oligodendroglial Cdk4-dependent pathways to neurodegenerative and demyelinating disorders.

### Methods

#### Animals

Mice were maintained in a temperature-controlled facility on a 12-h light/dark cycle with ad libitum access to food and water. Animal care and procedures complied with the Swiss National Institutional Guidelines of Animal Experimentation (OExA; 455.163) under licenses VD3637 and VD4040 issued by the Vétérinaire Cantonal (Vaud, Switzerland). Male C57BL/6J mice were obtained from Janvier Laboratories (France). Cdk4+/+ and Cdk4-/-mice^4,6,7^ were generated by crossing Cdk4neo/neo mimice^6^ with Cdk4 RIP-R24CTg/Tg mice, restoring insulin production and normal glycaemia (Supplementary Data Fig. 1). Olig2-Cre mice (RRID:IMSR_JAX:025567; Jackson Laboratories) and tdTomatoflox/flox mice (RRID:IMSR_JAX:007914; Jackson Laboratories), on a C57BL/6 background, were intercrossed with Cdk4flox/flox mice (generated with Cyagen Biosciences) to generate Cdk4OligKO mice (Cdk4flox/flox; Olig2-Cre+/− and Cdk4flox/flox; Olig2-Cre-/-littermate controls) and Cdk4OligKOTomato mice (Cdk4flox/flox; Olig2-Cre+/−; tdTomatoflox/flox and Cdk4+/+; Olig2-Cre+/−; tdTomatoflox/flox littermate controls).Genotypes were validated by PCR. Cdk4+/+ and Cdk4-/- mice were genotyped using WT_Fw 5′-TGTGTGATCCTCTTTGTGCC-3′, WT_Rev 5′-GTAGCACAGACATCCATCAGC-3′, Neo_Rev 5′-CAGCTCATTCCTCCCACTCA-3′, and RIP-R24C primers 5′-GGCCTCACCCTCTCTGAGACAAT-3′ and 5′-TAACAAGGCCACCTCACGAA-3′. The Cdk4 floxed allele was genotyped using Cdk4 Flox_Fw 5′-TAGCTCGCGGCCTGTGTCTA-3′ and Cdk4 Flox_Rev 5′-GGGCCACCTTCCATAATCAGC-3′.

#### Blood measurements

Blood glucose was measured from tail-vein blood using an Accu-Chek Aviva meter and strips (Roche O6453988). Serum insulin (Mercodia 10-1247-01) and glycerol (Sigma MAK117) were measured according to the manufacturers’ instructions and read on a BioTek Epoch 2 microplate reader (Agilent Technologies). Plasma cortisol and ACTH were quantified using multiplex ELISA kits (Millipore Sigma MSHMAG-21K and MPTMAG-49K) and a Bio-Plex 200 Luminex system with xMAP technology (Bio-Rad).

#### Physiological measurements of metabolic parameters and water balance

Body composition was measured using an EchoMRI 3-in-1 device (EchoMRI LLC). For water-balance studies, mice were individually housed with ad libitum food and water. After 10 days of acclimation, drinking behavior was assessed using automated home-cage monitoring (PhenoMaster, TSE Systems). Water consumption and urine production were also measured in metabolic cages (Tecniplast 3600M021) for four days, including two days of acclimation. Measurements were recorded every 24 h, and the mean of the final two days was analyzed.

#### Behavioral tests

Mice were housed with littermates (2–4 per cage) under a reversed light/dark cycle for at least two weeks before testing. Tests were performed during the active phase, with 4–7 days between tests, under red light in an isolated room. Time spent in and entries into zones of interest were analyzed with EthoVision XT; distance travelled was also analyzed for the open-field (OF) and light–dark box (LDB) tests.

For OF, novelty feeding (NF), and novelty-suppressed feeding (NSF) tests, mice were placed for 15 min in a 50 × 50 cm arena. For NF and NSF, food was placed in the central 10 × 10 cm zone; NSF mice were food-deprived for 16 h before testing. The LDB test was performed for 15 min in an acrylic box (Noldus NDS-Dark) comprising a covered dark compartment (16 × 20 cm) and an illuminated open compartment (40 × 20 cm; 80 lux) connected by a door.

For the social interaction test, mice explored an open-field arena containing an empty transparent-bar cage for 15 min (“no target”), followed by 15 min with an unfamiliar 6–8-week-old same-sex juvenile in the cage (“target”). Interaction time was quantified with EthoVision. Arenas and enclosures were cleaned with 75% ethanol between animals.

#### Histology

Tissue preparation was performed as described previously^52^. Mice were deeply anesthetized with sodium pentobarbital (100 mg/kg, intraperitoneal) and intracardially perfused with PBS followed by 4% paraformaldehyde (PFA) in PBS. Brains were postfixed for 1 h in 4% PFA at 4°C, cryoprotected in 30% sucrose for 48 h, embedded in Tissue-Tek O.C.T. (Sakura #4583), frozen on dry ice, and cut into four sets of 20-µm coronal sections on a cryostat (Thermo Fisher Scientific NX50). Luxol Fast Blue staining was performed using the NeuronMyelinStain Kit (HTKNS1225-1) according to the manufacturer’s instructions.

Immunofluorescence was performed as described previously ^52^. Sections were blocked for 20 min at room temperature (RT) in 2% donkey serum in PBS/0.3% Triton X-100, incubated overnight at 4°C with primary antibodies (Table 2), washed, and incubated for 2.5 h at RT with secondary antibodies (Table 2) and/or FluoroMyelin Red (1:300; Thermo Fisher Scientific F34652). Nuclei were stained with Hoechst 33342 (Life Technologies H21492).

**Table 1:**
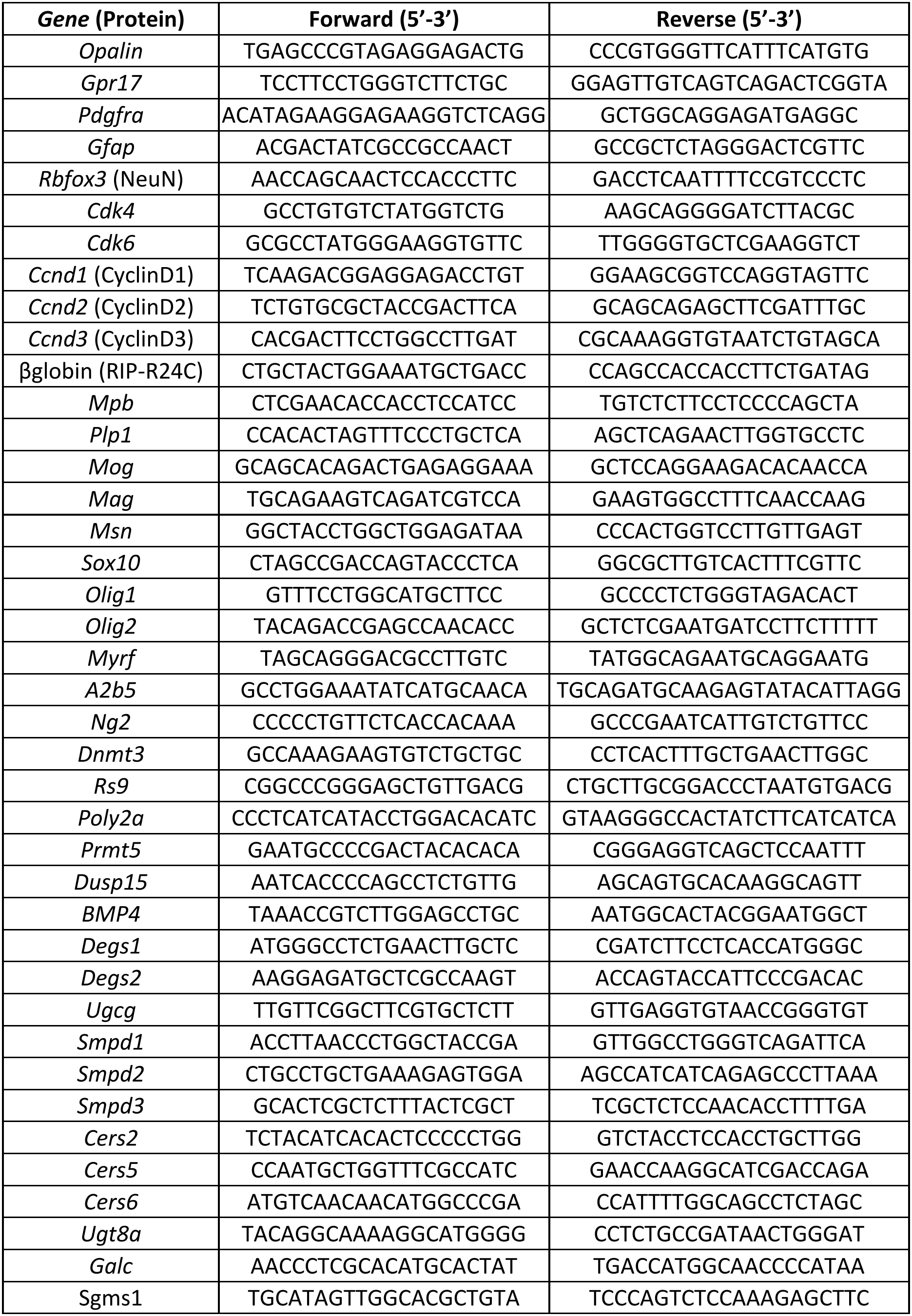
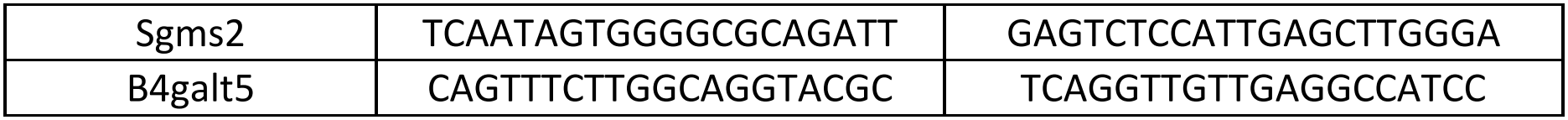
Sequences of the primers used for RT‒qPCR.

**Table 2:** Antibodies used for immunofluorescence staining.

| **Antibody** | **Source and product No.** | **Working dilution** |
|---|---|---|
| Rabbit anti-NG2 | Millipore, AB5320 | 1/250 |
| Mouse anti-APC | Abcam [CC-1], ab16794 | 1/250 |
| Goat anti-Sox10 | Novus Biologicals, AF2864 | 1/100 |
| Rabbit anti-Oxytocin | ImmunoStar, 20068 | 1/2500 |
| Guinea pig anti-AVP | BMA Biomedicals, T-5048 | 1/250 |
| Rabbit anti-Olig2 | Abcam, ab109186 | 1/100 |
| Goat anti-Tomato | SicGen AB8181 | 1/800 |
| Mouse anti-NeuN | Merck, MAB377 | 1/500 |
| Donkey anti-rabbit AF488 | Jackson ImmunoResearch, 711-545-152 | 1/500 |
| Donkey anti-mouse AF594 | Jackson ImmunoResearch,715-586-150 | 1/500 |
| Donkey anti-mouse AF647 | Jackson ImmunoResearch, 715-606-150 | 1/500 |
| Donkey anti-goat AF594 | Jackson ImmunoResearch, 705-586-147 | 1/500 |
| Donkey anti-goat AF647 | Jackson ImmunoResearch, 705-605-147 | 1/500 |
| Donkey anti-guinea pig AF647 | Jackson ImmunoResearch 706-605-148 | 1/500 |

BaseScope in situ hybridization coupled with immunofluorescence was performed using BaseScope Detection Reagents-RED (Bio-Techne 323910) according to the manufacturer’s instructions. Sections were postfixed, dehydrated, treated with H2O2, subjected to codetection target retrieval, and incubated with primary antibodies (Table 2). After protease IV treatment, sections were hybridized for 2 h at 40°C with the Cdk4 BaseScope probe (Bio-Techne 1216931-C1), amplified through AMP1–AMP8, developed, blocked with codetection blocker, and incubated with secondary antibodies (Table 2).

### Image acquisition and quantification

Luxol Fast Blue and immunofluorescence images were acquired using a Zeiss Axio Imager M1 or inverted Zeiss Apotome.2 microscope with a 20× objective.

Myelin and peptide content in the median eminence (ME) was quantified in Fiji/ImageJ2 across the entire anatomically defined ME and expressed as percentage labelled area. Measurements from multiple sections were averaged per animal before statistical analysis.

Oligodendroglial cells and neurons were quantified using QuPath v0.4.4/0.5.1. Nuclei were detected with StarDist, and marker-positive cells were identified using intensity-based classifiers. For BaseScope coupled with immunofluorescence, z-stacks were acquired at 1-µm intervals (5–7 planes); Cdk4 puncta were assigned to segmented cells, and cells containing ≥2 puncta were considered Cdk4-positive^68^;^69^. Automated classifications were visually verified, and measurements from multiple sections were averaged per animal. Quantifications were performed on 8-bit TIFF images exported from the original CZI files. Counts are reported as densities, or proportions relative to total nuclei or the indicated marker-positive population, as specified in the figure legends. Illustrations correspond to maximum-intensity projections of 5–7 optical sections.

#### Magnetic bead-based separation of cells and myelin and FACS analysis

Brain regions were dissociated with papain (Worthington Biochemical Corporation) according to the manufacturer’s instructions. For oligodendrocyte and OPC isolation, five hypothalami per genotype and experimental condition were pooled. Cells were incubated with anti-O4 (1:100; Miltenyi Biotec 130-094-543) or anti-CD140a/PDGFRα (1:10; Miltenyi Biotec 130-101-502), magnetically separated, and collected in Tri Reagent for RNA extraction.

For myelin isolation, homogenized tissues were incubated with myelin beads (1:10; Miltenyi Biotec 130-104-262) and APC-conjugated secondary antibodies (1:10; Miltenyi Biotec 130-124-695) and magnetically separated. The nonmyelinated fraction was incubated with APC-conjugated anti-O4 antibody (1:130; Miltenyi Biotec 130-118-978). Flow cytometry was performed using Accuri cytometers and analyzed with FlowJo v10.10.0. Debris and instrumental noise were excluded by FSC/SSC gating, and positive populations were defined using unstained controls. Myelin amount was calculated from event concentration, sample volume, dilution, and tissue weight using the manufacturer’s calibration equation. O4+ cells were quantified as a percentage of gated events after debris exclusion, with 50,000 events acquired per sample. Biological replicates were individual animals; WT and KO samples were processed in parallel using identical procedures and analysis pipelines.

#### RNA extraction and RT–PCR

Tissues were homogenized in Tri Reagent (Sigma-Aldrich T9424), and RNA was extracted as previously described7. RNA concentration was measured by NanoDrop. For reverse transcription, 500–1,000 ng hypothalamic RNA was processed with SuperScript II (Invitrogen 18064014), whereas total-brain RNA was processed with PrimeScript RTase (TaKaRa RR092A), according to the manufacturers’ instructions. qPCR was performed with SYBR Green (Roche 04913914001) on a 7900HT Fast Real-Time PCR System (Applied Biosystems). Relative expression was calculated from comparative Ct values normalized to the mean of the housekeeping genes RS9 and Poly2a. Primer sequences are listed in Table 1.

#### Transmission electron microscopy

Mice were deeply anesthetized with sodium pentobarbital (100 mg/kg, intraperitoneal) and perfused with PBS followed by 2.5% glutaraldehyde in 0.1 M phosphate buffer (PB). Brains were postfixed overnight at 4°C, and 80-µm frontal sections were cut on a Leica VT1000S vibratome. Sections were postfixed for 1 h at RT in 1% osmium tetroxide/1.5% potassium ferrocyanide in PB, washed, dehydrated through graded acetone, infiltrated with Epon resin, mounted between Aclar sheets, and polymerized for 48 h at 60°C. Regions of interest were embedded, ultrathin-sectioned on a Leica Ultracut, collected on PEI-coated copper slot grids, and poststained with 2% uranyl acetate and Reynolds lead citrate.

Large montages were acquired on a Philips CM100 transmission electron microscope at 80 kV using a TVIPS TemCam-F416 camera at a magnification of 6,700x, comparable to that previously used for quantitative assessments of myelin ultrastructure ^70^,with calibrated pixel sizes ranging from 4.08 to 4.301nm/pixel. Images were aligned and stitched with Blendmont in IMOD54^71^. The original calibrated pixel size was preserved during montage reconstruction.

Ultrastructural quantification was performed in Fiji/ImageJ2 in the dorsal ME parenchyma. One section at a comparable anatomical level was analyzed per animal using ten standardized grid fields containing axons (total area, 1,000 µm² per animal). All axons in sampled fields were classified as myelinated or unmyelinated. Separated myelin lamellae were recorded for each myelinated axon and expressed as the percentage of myelinated axons in categories 1–4. For g-ratio analysis, only axons with clearly identifiable, structurally intact myelin sheaths without lamellar separation were included. Animal-level mean values were used as independent biological replicates.

### Single-cell RNA-seq analysis of extracted data

Log-transformed TPM expression data from the public hypothalamic single-cell RNA-seq dataset GEO GSE8754427 ^38^ (adult 8–10-week-old female B6D2F1 mice fed a normal diet) were analyzed in RStudio to examine Cdk2, Cdk4, and Cdk6 expression across 45 pre-identified cell clusters.

### Single-cell RNA-seq and analysis

Single-cell RNA-seq data generated in this study are available under GEO accession GSE295377. Hypothalami from Cdk4+/+ (n = 4) and Cdk4-/-(n = 4) mice were dissociated with papain (Worthington Biochemical Corporation). Cells were fixed using the Chromium Next GEM Single Cell Fixed RNA Sample Preparation Kit (10x Genomics 1000414; protocol CG000478), cryopreserved in 10% glycerol, stored at −80°C, then thawed, resuspended in 0.5× PBS/0.02% BSA/0.2 U/µl RNase inhibitor, counted using a LUNA FX7 system, and processed immediately.

Fixed-cell profiling used the 10x Genomics Single-Cell Gene Expression Flex Kit v1 (protocol CG000527) and Mouse Transcriptome Probe Set v1.0.1. Samples were hybridized for 22 h at 4°C; approximately 80,000 hybridized cells were pooled as a 4-plex and processed on the Chromium X system. Libraries were prepared with 12 indexing-PCR cycles, quantified by Qubit, assessed using an Agilent fragment analyzer, and sequenced on an Illumina NovaSeq 6000 v1.5 flow cell (28/10/10/91 cycles for read 1/i7/i5/read 2). Demultiplexing used bcl2fastq2 v2.20 and primary analysis used Cell Ranger v7.0.1.

Downstream analyses used Seurat v4.1.4^72^ and DESeq2 v1.42.1^73^ in R. Cells with <200 or >9,000 detected genes or ≥10% mitochondrial genes were excluded. Seurat was used for normalization, dimensionality reduction, and Louvain clustering (resolution 1; principal components 1–30). Clusters were annotated using a single-cell atlas^74^ and manually curated using established markers; marker genes were identified with FindAllMarkers. Differential expression used a pseudobulk approach in which counts from cells within each cluster were summed per animal and analyzed with DESeq2 (n = 4 Cdk4+/+ and n = 4 Cdk4-/-mice); adjusted p < 0.05 defined differential expression. GSEA^75^ was performed with clusterProfiler^73^ v4.4.4 using Mouse Hallmark and Mouse Ontology gene sets from MSigDB v6.2^76^.

#### Lipidomics

Mice were euthanized by isoflurane overdose and decapitation. Hypothalami were extracted in 150 µl isopropanol containing a mixture of 75 isotopically labelled internal standards spanning lipid classes and fatty-acid compositions. Samples were homogenized twice for 20 s at 10,000 rpm with ceramic beads (Cryolys Precellys) and centrifuged for 15 min at 4,000 × g and 4°C; supernatants were analyzed by LC-MS/MS. The internal-standard mixture comprised Ultimate Splash One (69 standards; Avanti) plus HCER(d18:1/15:0)d5, LCER(d18:1/15:0)d5, DCER(d18:1/13:0)d5, arachidonic acid(20:4)d8, docosahexaenoic acid(22:6)d5, and eicosapentaenoic acid(20:5)d5 (Sigma-Aldrich).

Protein pellets were lysed in 20 mM Tris-HCl (pH 7.5), 4 M guanidine hydrochloride, 150 mM NaCl, 1 mM Na2EDTA, 1 mM EGTA, 1% Triton, 2.5 mM sodium pyrophosphate, 1 mM β-glycerophosphate, 1 mM Na3VO4, and 1 µg/ml leupeptin, and total protein was quantified by BCA assay (Thermo Scientific).

Lipids were analyzed by HILIC ESI-MS/MS ^77^ ^78^ in positive and negative modes on a TSQ Altis system (Thermo Scientific) with an Acquity BEH Amide Premier column (1.7 µm, 100 × 2.1 mm; Waters). Mobile phases were 10 mM ammonium acetate in acetonitrile:H2O (95:5; A) and (50:50; B). The gradient was 0.1–20% B over 2 min and 20–80% B over 3 min, followed by 3 min re-equilibration (600 µl/min; 45°C; 2-µl injection). HESI settings were +3,500 V/−2,500 V, sheath gas 60 au, auxiliary gas 15 au, sweep gas 1 au, and 350°C source/vaporizer temperatures. Data were acquired by timed selected-reaction monitoring. After screening ∼1,900 lipid species, species with QC CV <30% and intensity ≥1,000 ion counts were retained. Pooled QC samples were analyzed throughout the run to correct signal drift^79^.

Raw data were processed with TraceFinder v4.1 (Thermo Fisher Scientific). Estimated lipid concentrations were calculated by single-point calibration against the most structurally similar internal standard ^80^. For each lipid species, the concentration was calculated as follows: [area of the analyte SRM]/[area of the most structurally similar internal standard SRM] × [internal standard concentration in nmol/L]. Results are presented as fold changes in lipid proportions normalized to total hypothalamic lipid content in Cdk4-/-relative to Cdk4+/+ mice, with adjusted p values. Circular bar plots were generated in R, and Lipid Ontology enrichment was performed using LION/web.

### In Vitro Kinase Essay and Liquid Chromatography-Mass Spectrometry analyses

Recombinant CDK4–Cyclin D3 (ProQinase 014-0373-1; 0.025 µg/µl) was incubated with Olig2 (Abcam ab169905; 0.04 µg/µl) in kinase buffer (50 mM Tris-HCl pH 7.5, 150 mM NaCl, 1 mM MgCl2, 1 mM DTT, 0.05 mM Na3VO4, 0.5 mM β-glycerophosphate) containing 4 mM ATP for 1 h at 30°C. Reactions were stopped on ice; a control lacking CDK4–Cyclin D3 was included.

Samples were heated for 5 min at 75°C, alkylated with chloroacetamide (32 mM final) for 45 min at RT in the dark, digested with 0.1 µg trypsin (Promega V5073) for 1.5 h at 37°C, and acidified with 0.5% formic acid. Two sample volumes of isopropanol containing 1% TFA were added to the digests, and peptides were desalted on Oasis MCX strong-cation-exchange plates (Waters), eluted with 80% acetonitrile/19% water/1% ammonia, and dried by centrifugal evaporation.

Data-dependent LC-MS/MS was performed on a Fusion Tribrid Orbitrap mass spectrometer coupled to an Ultimate 3000 RSLCnano HPLC system. Peptides were separated on a 45-cm C18 column (75 µm ID, 100 Å, 1.9-µm particles) using a 4–90% acetonitrile gradient in 0.1% formic acid at 250 nl/min over 65 min. Full scans were acquired at 120,000 resolution; 2+ to 5+ precursors were selected in 0.6-s cycles, fragmented by HCD at 32% normalized collision energy with a 1.6-Th isolation window, and MS2 spectra were acquired at 15,000 resolution with 60-s dynamic exclusion.

MS data were searched with Mascot 2.8 against a database containing trypsin, common contaminants, and proteins of interest. Searches allowed two missed tryptic cleavages, 10-ppm precursor and 0.02-Da fragment tolerances, fixed cysteine carbamidomethylation, and variable protein N-terminal acetylation, methionine oxidation, and Ser/Thr/Tyr phosphorylation. Peptide traces were extracted and integrated manually using FreeStyle 1.8 SP2 (Thermo Fisher Scientific).

### Cell culture and transfection

Mouse oligodendrocytes (CELPRO ML1004-02S; passages P14–P19) were cultured on poly-D-lysine-coated dishes (0.1 mg/ml) in RPMI GlutaMAX medium (Gibco 61870-010) supplemented with 10% FBS and 1% penicillin–streptomycin at 37°C and 5% CO2. Cells were transiently transfected in suspension using X-tremeGENE (Roche 06366236001) in Opti-MEM and plated in 12- or 96-well plates (0.5 or 0.0625 µg plasmid DNA per well, respectively). Constructs included Olig2WT (Addgene #53858; RRID:Addgene_53858), Olig2-S14A, and Olig2-3A (S10A/S13A/S14A). Luciferase experiments used an E-box-driven Renilla reporter (7xE-Box::Renilla; Addgene #124532), a PGK-driven Renilla reporter64 as negative control, and empty vector as an additional control.

Twenty-four hours after transfection, cells were treated with the CDK2 inhibitor AUZ454 (10 µM; MedChemExpress HY-15004). Where indicated, abemaciclib (CDK4/6 inhibitor; 0.5 µM; MedChemExpress HY-16297) or DMSO vehicle was applied for 48 h before Western blot or luminescence analysis. Experiments used 4–6 independent cultures (N), with 2–3 technical-replicate wells per condition per culture; each plotted N value represents the mean of its technical replicates.

#### Protein extraction and Western blot analysis

Western blotting was performed as described previously^65^. Proteins from hypothalamus, brain excluding hypothalamus, or cultured oligodendrocytes were extracted in RIPA buffer containing protease and phosphatase inhibitors, separated by 10% SDS-PAGE, and transferred to nitrocellulose or PVDF membranes. Membranes were blocked for 30 min at RT in 5% non-fat milk/TBST and incubated overnight with rabbit anti-Cdk4 (Santa Cruz sc-260, 1:2,000), rabbit anti-p-Olig2 Ser10/13/14 (Abcam ab183487, 1:1,000), rabbit anti-Olig2 (Abcam ab109186, 1:1,000), rabbit anti-Ugt8 (Proteintech 17982-1-AP, 1:1,000), or goat anti-Cre (Scigen AB0124-200, 1:500). Detection used goat anti-rabbit HRP (Cell Signaling Technology #7074P2, 1:5,000) or donkey anti-goat Alexa Fluor 488 (Thermo Fisher Scientific A32814), followed by ECL. Bands were imaged on a Fusion FX system (Vilber), quantified in Fiji/ImageJ2, and normalized to total protein measured with MemCode Reversible Protein Stain. Membranes were stripped and reprobed when required.

#### Renilla luminescence assay

Renilla luciferase activity was measured using a Promega kit (E2940) on a Tecan plate reader according to the manufacturer’s instructions. Background from untransfected cells was subtracted and values were normalized to total protein per well. PGK-driven Renilla co-transfected with Olig2 served as a negative control and E-box-driven Renilla with Olig2 as a positive control.

#### Statistical analysis

Data are presented as mean ± SEM and were analyzed using GraphPad Prism 10.0.2. Normality was assessed with the Shapiro–Wilk test. Two-group comparisons used unpaired two-tailed Student’s t-tests for normally distributed data or Mann–Whitney tests otherwise. Two-way ANOVA followed by Sidak’s multiple-comparisons test was used for two-variable analyses. Where appropriate, one-way ANOVA followed by Sidak’s test or one-way repeated-measures ANOVA followed by Tukey’s test was used, as indicated in the figure legends. For in vivo experiments, n generally denotes animals unless otherwise stated. For isolated cell populations, each n denotes an independent experiment and may represent pooled hypothalami, as specified in the figure legends. For cell culture experiments, N denotes independent cultures, and each value represents the mean of technical replicates. Exact sample sizes are given in the figure legends. P < 0.05 was considered statistically significant.

## Data availability

Source Data are provided with this paper. The single-cell RNA-seq data generated in this study have been deposited in the Gene Expression Omnibus under accession number GSE295377. The lipidomics data are provided in the Source Data. Additional data are available from the corresponding author upon reasonable request.

## Code availability

No custom code was generated for this study. Analyses were performed using standard software, packages and workflows, including CellRanger, Seurat, DESeq2, ClusterProfiler, Fiji/ImageJ2, QuPath/StarDist, R and LION/web, as described in the Methods.

## ACKNOWLEDGEMENTS

We thank Corinne Peter and Dr Julien Marquis from the Genomics Technologies Facility for their expertise in single-cell RNA-seq. We also thank Nicolas Guex from the Bioinformatics Competence Center for advice on single-cell RNA-seq experimental design and analysis. We thank Manfredo Quadroni and Patrice Waridel from the Proteomics Analysis Facility for LC–MS/MS experiments and analysis, and Jean Daraspe, Alexandra Schmitt and Christel Genoud from the Electron Microscopy Facility for TEM experiments, image acquisition and expertise. We also thank Laure Chérix and Mathieu Piguet for animal care, and David Gatfield for providing the PGK-driven Renilla luciferase reporter plasmid. This work was supported by the Novartis Foundation for Medical-Biological Research (#22B129) and the Swiss National Science Foundation (grant no. 310030_207688).

## AUTHOR CONTRIBUTIONS

Conceptualization: L.F.C. and Sa.Ge. Methodology: N.G., C.R., H.G.A., J.I., Se.Ga., L.F.C. and Sa.Ge. Investigation: N.G., X.B., C.R., G.N., K.P., J.L.A., V.B., K.H., D.Z., Se.Ga. and Sa.Ge. Formal analysis: N.G., X.B., G.N., K.P. and Sa.Ge. Lipidomics experiments and analyses: H.G.A. and J.I. Computational analysis of single-cell RNA-seq data: G.A. Computational analysis of bulk RNA-seq data: S.C. Writing – original draft: Sa.Ge. Writing – review and editing: G.A., Se.Ga, L.F.C. and Sa.Ge. Funding acquisition: L.F.C. and Sa.Ge.

## Supplementary Data

**Supplementary Data 1:**
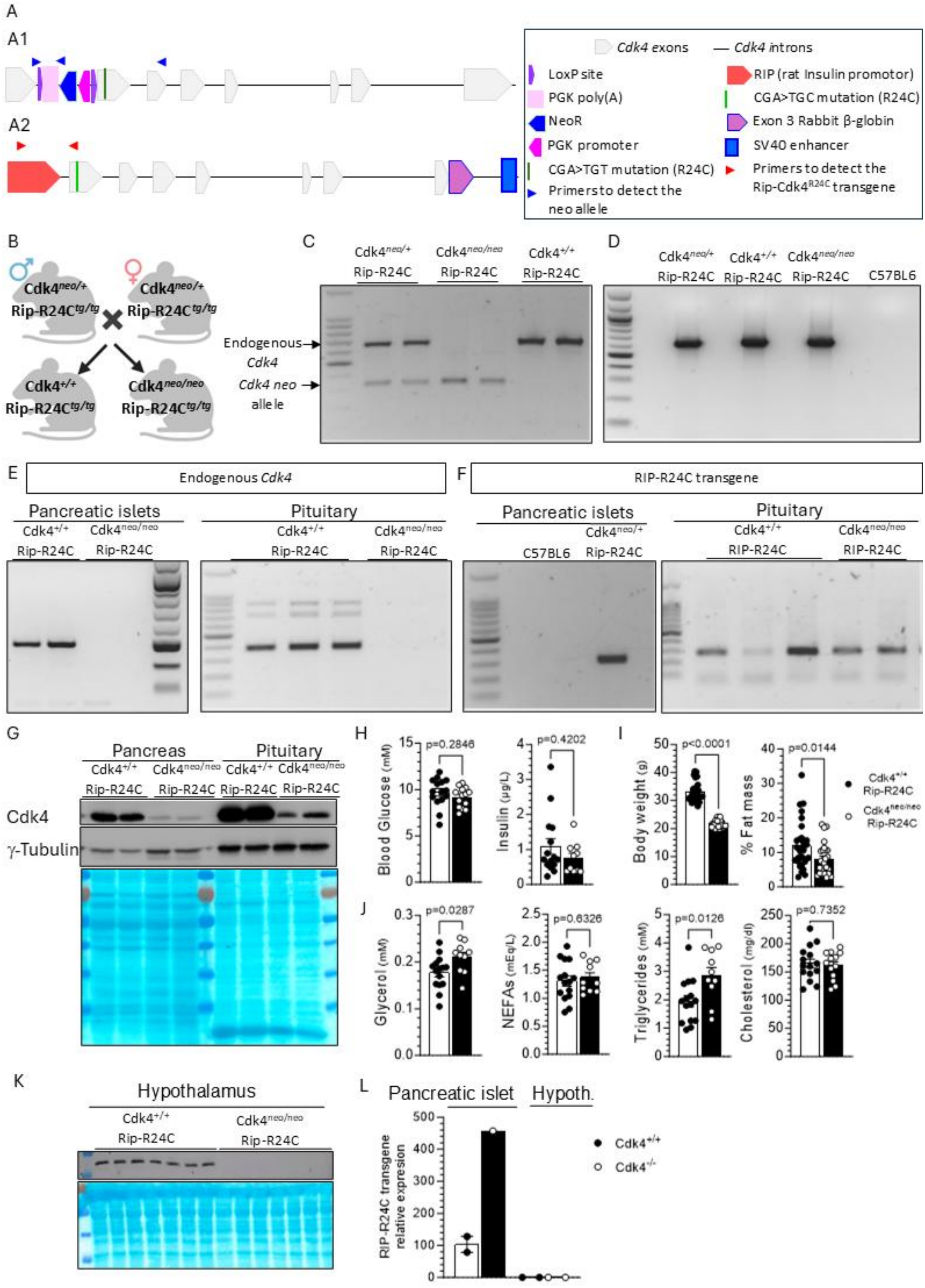
Genetic and physiological characterization of Cdk4neo/neo RIP-R24CTg/Tg mice, referred to as Cdk4-/-mice. (A) Cdk4 Neo allele (A1) and RIP-CDK4R24C transgene (A2, referred to as RIP-R24C). (B) Breeding strategy. (C) Genotyping for the presence of the Cdk4 Neo allele in genomic DNA (gDNA). (D) Genotyping of the RIP-CDK4R24C (RIP-R24C) transgene in gDNA. (E) PCR amplification of endogenous Cdk4 mRNA using pancreatic islet and pituitary cDNA from Cdk4+/+ RIP-R24CTg/Tg and Cdk4neo/neo RIP-R24CTg/Tg mice. (F) PCR amplification of the RIP-R24C transgene using pancreatic islet and pituitary cDNA from Cdk4+/+ RIP-R24CTg/Tg and Cdk4neo/neo RIP-R24CTg/Tg mice. (G) Cdk4 protein levels in the pancreas and pituitary glands from Cdk4+/+ RIP-R24CTg/Tg and Cdk4neo/neo RIP-R24CTg/Tg mice. Anti-γ-tubulin antibody and MemCode staining were used as loading controls. (H–J) Blood and physiological metabolic measurements in male Cdk4+/+ RIP-R24CTg/Tg and Cdk4neo/neo RIP-R24CTg/Tg mice aged 12–19 weeks. (H) Blood glucose (n = 15–14 per genotype) and insulin levels (n = 15–10 per genotype). (I) Body weight and percentage of fat mass (n = 30-26 per genotype). (J) Blood glycerol, non-esterified fatty acid (NEFA), and triglyceride levels (n = 15-10 per genotype), and cholesterol levels (n = 15-13 per genotype). (K) Cdk4 protein levels in the hypothalami of Cdk4+/+ and Cdk4-/-mice. MemCode staining was used as a loading control. (L) RT–qPCR analysis of the RIP-R24C transgene (rat β-globin) in pancreatic islets and hypothalami from mice of both genotypes. Statistical comparisons were performed using unpaired t-tests or Mann–Whitney tests. Data are presented as mean ± SEM.

**Supplementary Data 2:**
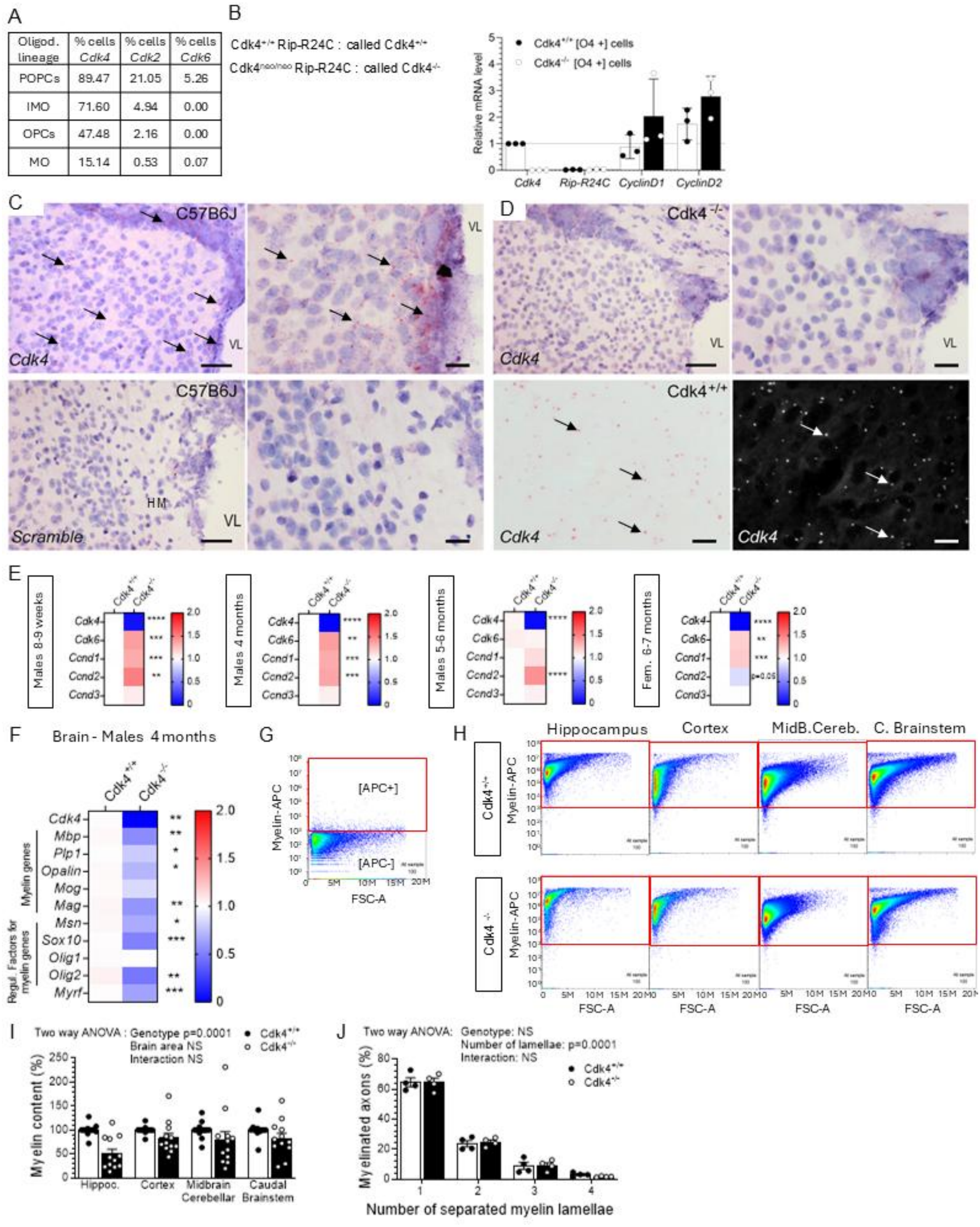
Characterization of Cdk4 and associated cell-cycle regulators, and myelin phenotype in hypothalamic and extra-hypothalamic regions of Cdk4-/-mice. (A) Tables showing the percentages of cells expressing Cdk4, Cdk2, and Cdk6 across oligodendrocyte lineage populations, extracted from single-cell RNA sequencing (GEO dataset GSE87544). (B) mRNA expression levels of Cdk4, Cyclin D1/D2, and the RIP-R24C transgene (rat β-globin) in O4+ cells from both genotypes (n = 3 independent experiments; each experiment used a pool of five hypothalami per genotype). (C–D) BaseScope in situ hybridization using a Cdk4 probe or scrambled probe performed on coronal brain sections from C57BL/6J, Cdk4−/−, and Cdk4+/+ mice, visualized by brightfield (C; D upper panels and lower left) or fluorescence microscopy (D lower right). (E) Heatmaps showing the relative expression levels of Cdk4, Cdk6, and Cyclins D1–D3 in male Cdk4+/+ and Cdk4-/-hypothalami at 8–9 weeks (n = 7 per genotype), 12–15 weeks (n = 8–9 per genotype), and 17–24 weeks (n = 13 per genotype), and in female mice aged 24–27 weeks (n = 12 per genotype). (F) Heatmaps illustrating the relative expression levels of myelin-related genes and transcription factors in brain excluding hypothalamus from male Cdk4+/+ and Cdk4-/- mice at 15–16 weeks (n = 5 per genotype). (G-I) Flow cytometry analysis and quantification of myelin content in hippocampus, cortex, caudal brainstem (pons and medulla), and midbrain–cerebellar regions isolated from male Cdk4+/+ and Cdk4-/- mice aged 17–21 weeks (n = 12 per genotype). Panel G shows the negative control (APC unstained). Red boxes indicate the selected population used for quantification. APC denotes allophycocyanin used in flow cytometry experiments. Myelin content is expressed as a percentage relative to control samples processed in parallel on the same experimental day. (J) Distribution of myelinated axons according to the number of separated myelin lamellae in the dorsal median eminence of male Cdk4+/+ and Cdk4-/- mice aged 15–18 weeks (n = 4 per genotype). Scale bars: (C left, D upper left) 50 µm; (C right, D upper right, and both lower panels) 20 µm. VL, lateral ventricle. Statistical comparisons were performed using unpaired t-tests or Mann–Whitney tests (E, F) or two-way ANOVA (I, J), as appropriate.

**Supplementary Data 3:**
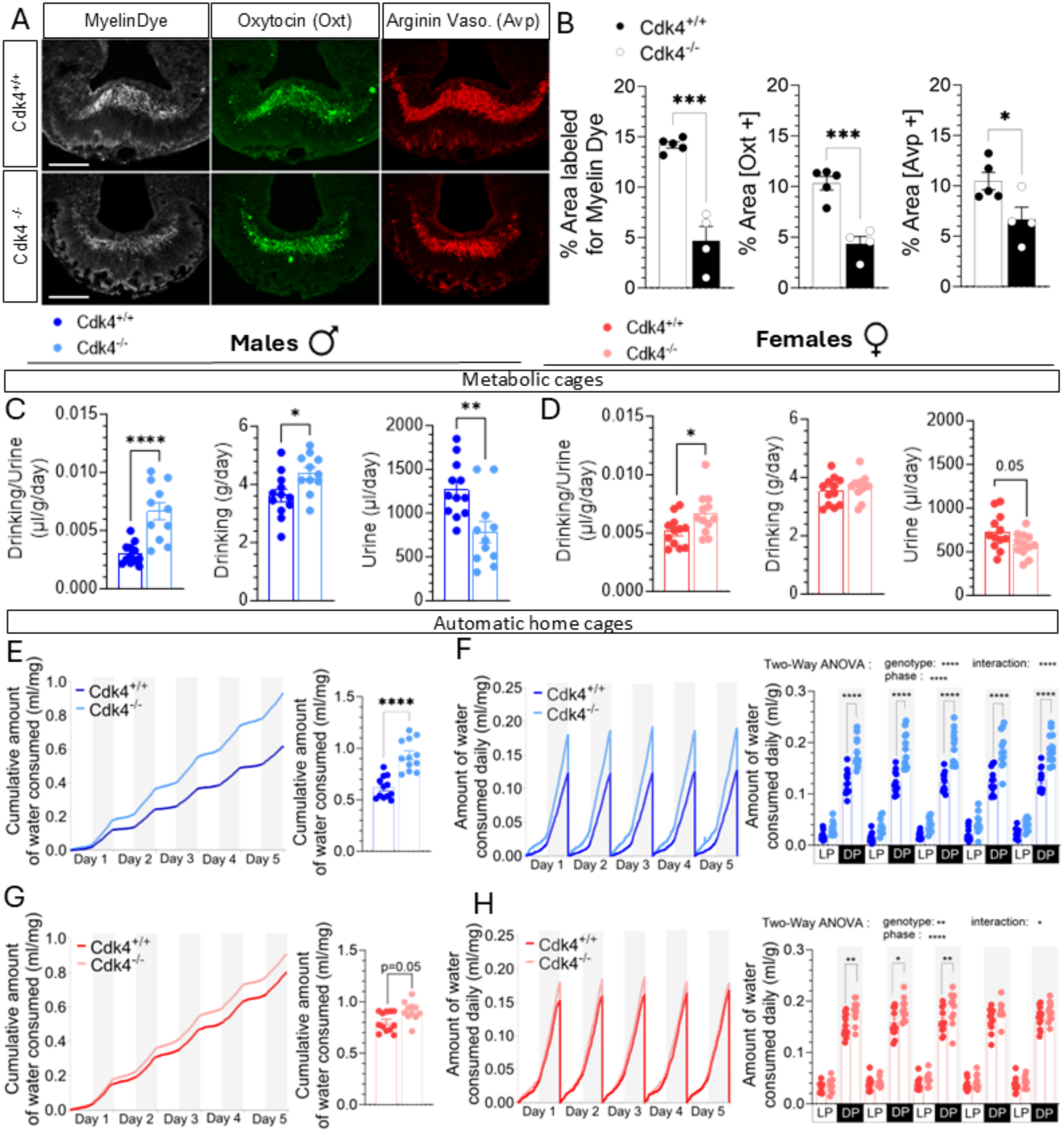
Cdk4-/- mice exhibit reduced Oxt and Avp staining in myelinated axons of the median eminence and altered water balance. (A–B) Representative images and quantitative MyelinDye staining and Oxt/Avp immunoreactivity in the median eminence (ME) of 15–18-week-old male Cdk4+/+ and Cdk4-/- mice (n = 4–5 per genotype). (C–L) Water-balance and home-cage phenotyping analyses in 5–6-month-old male and female Cdk4+/+ and Cdk4-/-mice. (C–D) Water consumption and urination patterns in male (C; n = 11–12 per genotype) and female (D; n = 12 per genotype) mice assessed in metabolic cages. (E–H) Cumulative and daily water consumption in male and female Cdk4+/+ and Cdk4-/- mice (n = 11–12 per genotype and sex) assessed in an automated home-cage phenotyping system and normalized to body weight at the beginning of the recording. Scale bars: 50 µm. Statistical analyses: for multiple comparisons, two-way ANOVA followed by Sidak’s test was performed. For simple comparisons, unpaired t-tests or Mann–Whitney tests were performed. ∗p < 0.05; ∗∗p < 0.01; ∗∗∗p < 0.001; ∗∗∗∗p < 0.0001. Data are presented as mean ± SEM.

**Supplementary Data 4:**
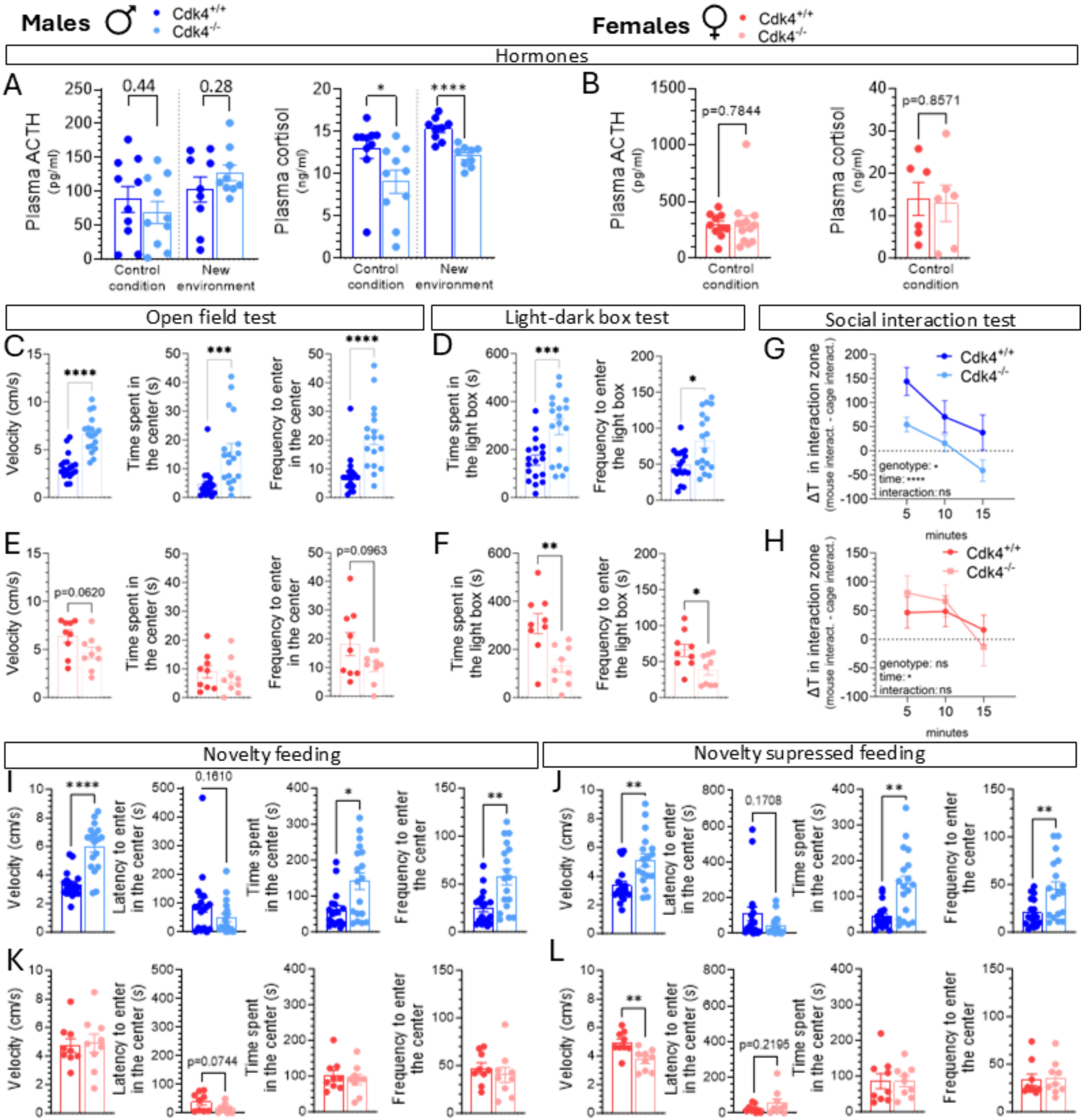
Stress- and anxiety-related phenotypes in Cdk4-/-mice. (A–B) Plasma adrenocorticotropic hormone (ACTH) and plasma cortisol levels in Cdk4+/+ and Cdk4-/- mice (n = 9-10 per genotype for males and n = 6-13 per genotype for females). Novel stressful conditions corresponded to confinement in a restricted environment of 60 cm² for 10 min. (C–F) Anxiety-like behaviours measured by the open field (OF) test (C, E) and light–dark box (LDB) test (D, F). (G, H) Social interaction (SI) test showing the time spent with a juvenile conspecific versus the time spent with an empty cage. (I–L) Approach-related and exploratory behaviours measured by the novelty feeding (I, K) and novelty-suppressed feeding (J, L) tests. Male and female Cdk4+/+ and Cdk4-/- mice were 5–6 months old, with n = 9 per genotype for females and n = 18 per genotype for males (from two cohorts). Statistical analyses: for multiple comparisons, two-way ANOVA followed by Sidak’s test was performed. For simple comparisons, unpaired t-tests or Mann–Whitney tests were performed. *p < 0.05; **p < 0.01; ***p < 0.001; ****p < 0.0001. Data are presented as mean ± SEM.

**Supplementary Data 5:**
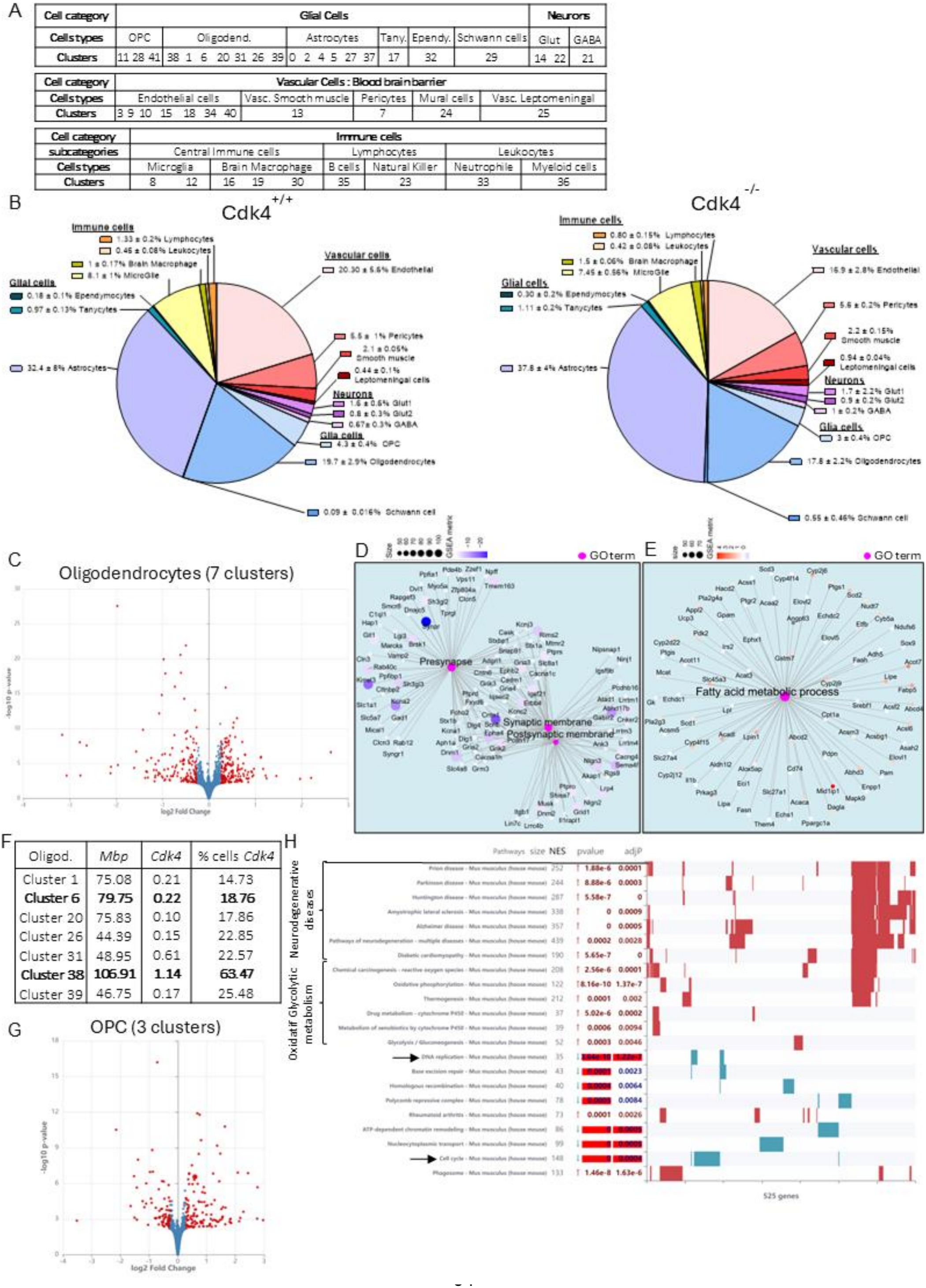
Clusters identified by single-cell RNA sequencing of hypothalami from Cdk4+/+ and Cdk4-/-mice, and associated changes in oligodendrocyte lineage gene expression. (A) Tables showing the assignment of clusters to different cell types and cell categories detected in the hypothalamus by single-cell RNA sequencing. (B) Pie charts representing the percentage of cells per cluster detected by single-cell RNA sequencing in fixed hypothalamic cells from 5-month-old male Cdk4+/+ (n = 4) and Cdk4-/-(n = 4) mice. (C) Volcano plot of differentially expressed genes (p-value < 0.05; fold change > 1.2) in hypothalamic oligodendrocytes from Cdk4+/+ and Cdk4-/-mice. (D–E) Cent plots illustrating gene set enrichment for synaptic membrane-related GO terms (D) and fatty acid metabolism-related GO terms (E). (F) Tables showing the normalized (non-logarithmic) expression of genes encoding myelin basic protein (Mbp) and Cdk4, and the percentages of cells expressing these genes per oligodendrocyte subcluster in Cdk4+/+ mouse hypothalami. (G) Volcano plot of differentially expressed genes (p-value < 0.05; fold change > 1.2) in hypothalamic OPCs from Cdk4+/+ and Cdk4-/-mice. (H) GSEA of OPC clusters (FDR < 10%) from Cdk4+/+ and Cdk4-/- mouse hypothalami. Abbreviations: GSEA, Gene Set Enrichment Analysis; NES, normalized enrichment score.

**Supplementary Data 6:**
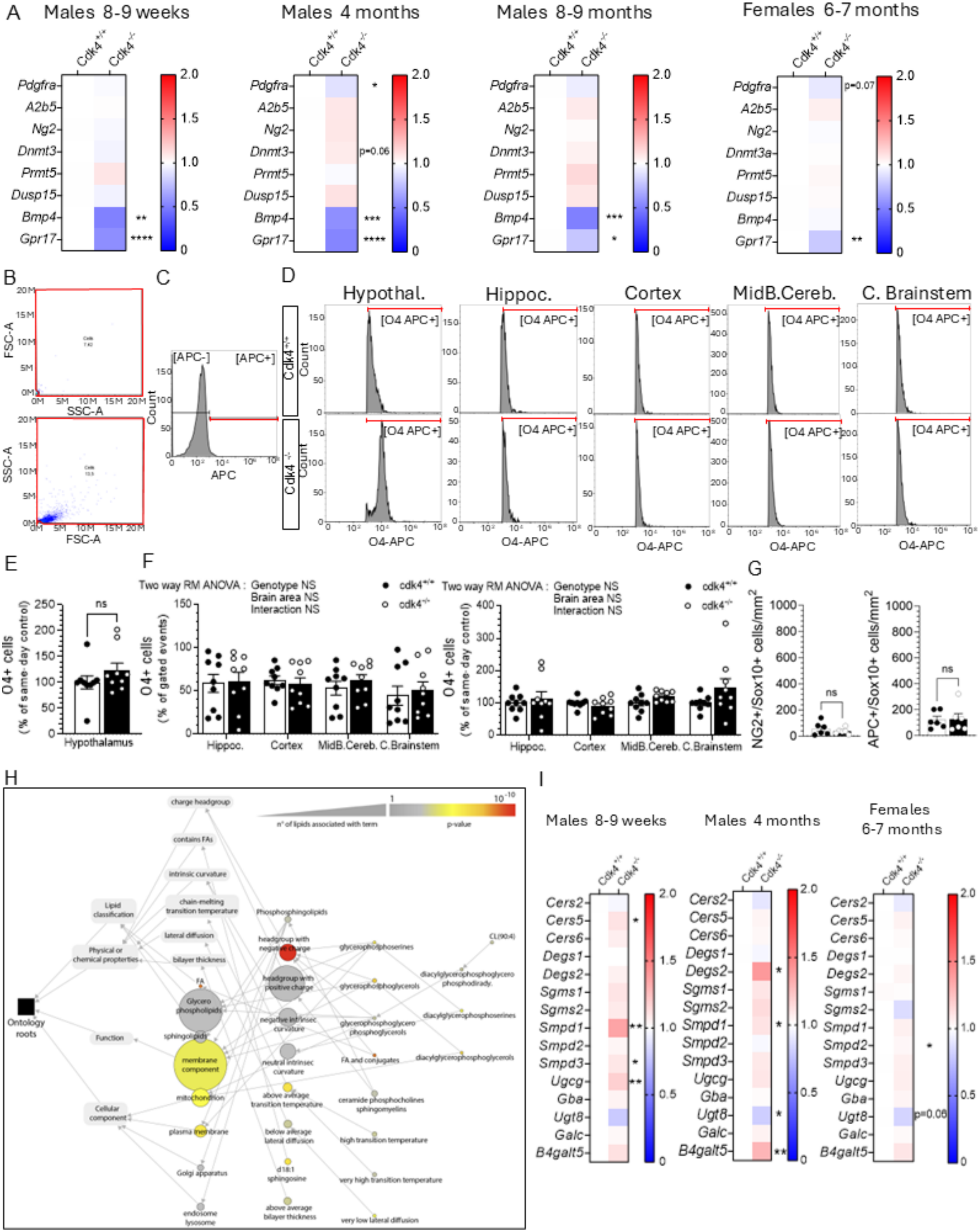
Oligodendrocyte formation and sphingolipid synthesis in the hypothalamus and brain of Cdk4-/-mice. (A) Heatmaps showing the relative expression levels of genes associated with oligodendrocyte progenitor markers and differentiation in hypothalami from male Cdk4+/+ and Cdk4-/- mice at 8–9 weeks (n = 7 per genotype), 12–15 weeks (n = 8–9 per genotype), and 8-9months of age (n = 7-8 per genotype), as well as female mice at 24–27 weeks of age (n = 12 per genotype). (B–F) Flow cytometry analysis and quantification of O4+ cells in the hypothalamus and extra-hypothalamic brain regions from male Cdk4+/+ and Cdk4-/- mice aged 17–21 weeks (n = 9 per genotype). Representative FSC/SSC density plots show background events (water control; debris gate, B top) and gated cell populations (B bottom). Fluorescence histograms of the unstained control (no O4-APC antibody; C) and O4-APC-stained samples (D) are shown. Gates used to exclude debris (FSC/SSC) and define the O4+ population (fluorescence) are indicated in red. APC fluorochrome denotes allophycocyanin in flow cytometry experiments. (E) Quantification of hypothalamic O4+ cells expressed as a percentage relative to control samples processed in parallel on the same experimental day. (F) Quantification of O4+ cells in the hippocampus, cortex, caudal brainstem (pons and medulla), and midbrain–cerebellar regions, expressed as a percentage of gated events after debris exclusion (left panels) or as a percentage relative to control samples processed in parallel on the same experimental day (right panels). (G) Quantification of NG2+/Sox10+ and APC+/Sox10+ cell densities in the median eminence of male Cdk4+/+ and Cdk4-/- mice (14–18 weeks, n = 6 per genotype). APC denotes adenomatous polyposis coli in immunofluorescence experiments. (H) Lipid Ontology (LION) enrichment analysis of significantly differentially abundant lipids in hypothalami from 4–5-month-old Cdk4+/+ and Cdk4-/- mice (n = 9 per genotype). (I) Heatmaps showing the relative expression levels of genes involved in sphingolipid metabolism in hypothalami from male mice at 8–9 weeks (n = 7 per genotype) and 12–15 weeks (n = 8–9 per genotype), and from female mice at 24–27 weeks (n = 12 per genotype). Statistical analyses were performed using unpaired two-tailed t-tests or Mann–Whitney tests as appropriate. Data are presented as mean ± SEM. *p < 0.05; **p < 0.01; ***p < 0.001; ****p < 0.0001.

**Supplementary Data 7:**
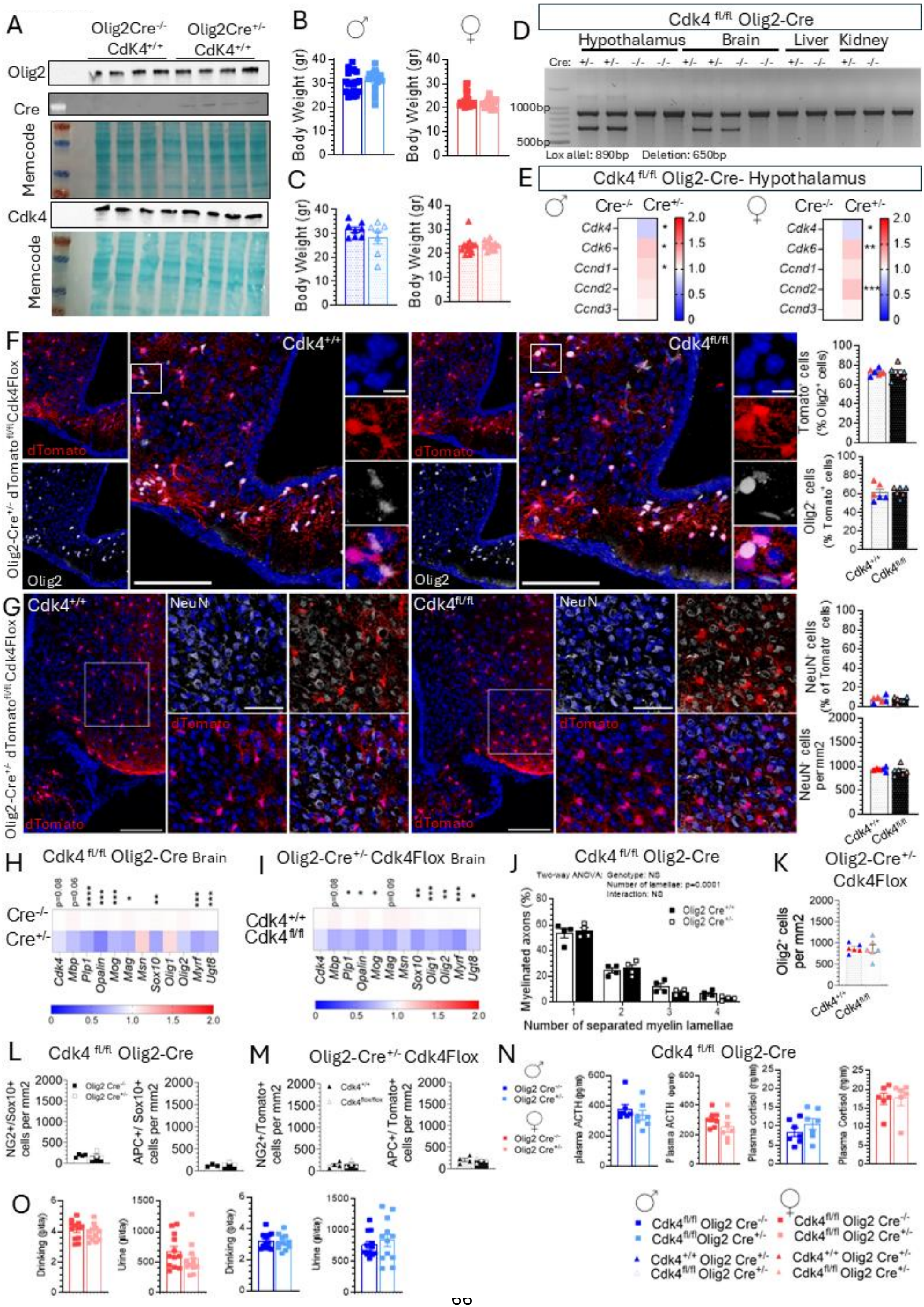
Characterization of central and peripheral features of oligodendroglial Cdk4 knockout models. (A) Western blot analysis of Olig2, Cdk4, and Cre in hypothalami from Cdk4+/+; Olig2-Cre-/- and Cdk4+/+; Olig2-Cre+/− mice. The membrane was sequentially probed for Olig2 (chemiluminescence) and Cre (Alexa Fluor 488). (B–C) Body weight analysis of Cdk4flox/flox; Olig2-Cre-/-and Cdk4flox/flox; Olig2-Cre+/− mice (B, 15–19 weeks, 19-20 per genotype and sex) and Cdk4+/+; Olig2-Cre+/−; tdTomatoflox/flox and Cdk4flox/flox; Olig2-Cre+/−; tdTomatoflox/flox mice (C, 12–17 weeks, 7-14 per genotype and sex) in males and females. (D) PCR detection of Cdk4 floxed and deleted alleles in hypothalamus, brain, liver, and kidney from Cdk4flox/flox; Olig2-Cre-/-and Cdk4flox/flox; Olig2-Cre+/− mice. (E) Heatmaps of Cdk4, Cdk6, and Cyclins D1–D3 expression in hypothalami from male (16 weeks, n = 7 per genotype) and female (13–15 weeks, n = 7–8 per genotype) Cdk4flox/flox; Olig2-Cre-/-and Cdk4flox/flox; Olig2-Cre+/− mice. (F) Representative immunofluorescence images of Olig2 and tdTomato and quantification of the proportion of Olig2+ cells that were Tomato+ and the proportion of Tomato+ cells that were Olig2-immunoreactive in the ventromedial arcuate nucleus and median eminence (ME) of Cdk4+/+; Olig2-Cre+/−; tdTomatoflox/flox and Cdk4flox/flox; Olig2-Cre+/−; tdTomatoflox/flox mice (15–17 weeks; n = 3 per genotype and sex). (G) Representative immunofluorescence images of NeuN and tdTomato and quantification of the proportion of Tomato+ cells that were NeuN-immunoreactive and NeuN+ cell density in the arcuate nucleus of Cdk4+/+; Olig2-Cre+/−; tdTomatoflox/flox and Cdk4flox/flox; Olig2-Cre+/−; tdTomatoflox/flox mice (15–17 weeks; n = 3 per genotype and sex). Boxes indicate representative regions shown as enlarged views. (H–I) Heatmaps of myelin-related genes in brain excluding hypothalamus from male Cdk4flox/flox; Olig2-Cre-/-and Cdk4flox/flox; Olig2-Cre+/− mice (22–25 weeks, n = 6–7 per genotype) and Cdk4+/+; Olig2-Cre+/−; tdTomatoflox/flox and Cdk4flox/flox; Olig2-Cre+/−; tdTomatoflox/flox mice (12–15 weeks, n = 5 per genotype). (J) Distribution of myelinated axons according to the number of separated myelin lamellae in Cdk4flox/flox; Olig2-Cre-/-and Cdk4flox/flox; Olig2-Cre+/− mice (n = 4 per genotype). (K–M) Quantification of Olig2+ cell density (K; n = 3 per genotype and sex), NG2+/Sox10+ and APC+/Sox10+ cell densities (L; n = 4 male mice per genotype), and NG2+/Tomato+ and APC+/Tomato+ cell densities (M; n = 3-4 male mice per genotype) in the median eminence. (N) Plasma ACTH and cortisol levels in 13–16-weeks-old male and female Cdk4flox/flox; Olig2-Cre-/-and Cdk4flox/flox; Olig2-Cre+/− mice (males: n = 7 per genotype for ACTH and cortisol; females: n = 7–8 per genotype for ACTH and n = 6 per genotype for cortisol). ((O) Water intake and urine output in metabolic cages in male and female Cdk4flox/flox; Olig2-Cre-/-and Cdk4flox/flox; Olig2-Cre+/− mice aged 19–24 weeks (n = 12 per genotype and ex). Blue dots indicate males and pink/red dots indicate females in F, G, and K. Scale bars: (F–G), 100 µm; enlarged views (F), 10 µm, (G), 50 µm. Statistical analyses: unpaired t-tests, Mann–Whitney tests, or two-way ANOVA followed by Sidak’s test, as appropriate. Data are presented as mean ± SEM.

**Supplementary Data 8:**
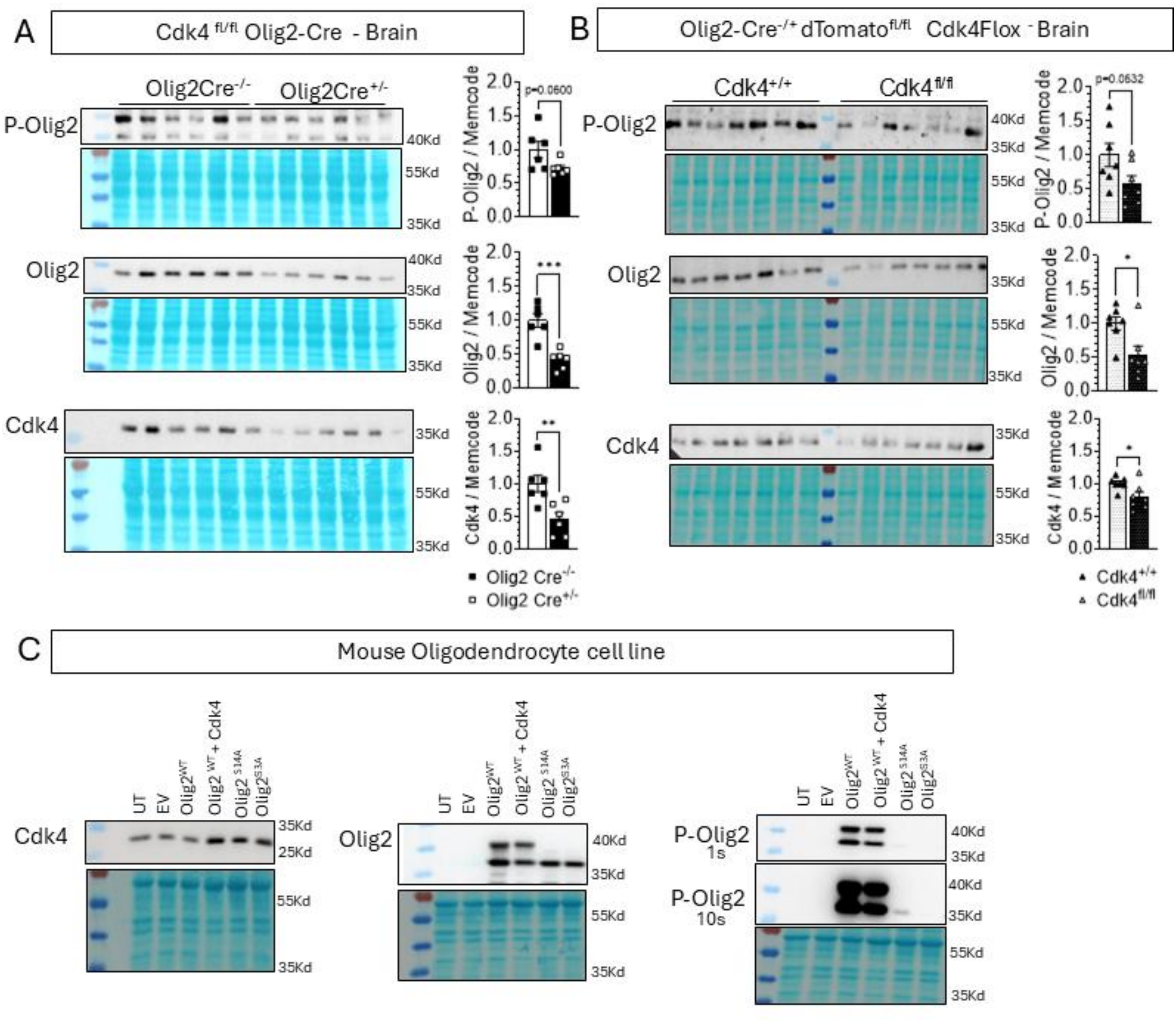
Cdk4 regulates Olig2 phosphorylation in oligodendroglial Cdk4 knockout models and primary oligodendrocytes. (A–B) Western blot analysis and quantification of phospho-Olig2 (Ser10/13/14), total Olig2, and Cdk4 protein levels in brain extracts excluding hypothalamus from Cdk4flox/flox; Olig2-Cre-/-and Cdk4flox/flox; Olig2-Cre+/− mice (Cdk4OligKO, males, 15–17 weeks, n = 6 per genotype), and from Cdk4+/+; Olig2-Cre+/−; tdTomatoflox/flox and Cdk4flox/flox; Olig2-Cre+/−; tdTomatoflox/flox mice (Cdk4OligKOTomato, males, 12-15 weeks, n = 7 per genotype). (C) Western blot analysis of Cdk4, total Olig2, and phospho-Olig2 (Ser10/13/14) in primary mouse oligodendrocyte cultures under the following conditions: untransfected (UF), empty vector (EV), wild-type Olig2 (Olig2WT), and phosphorylation-deficient mutants (Olig2-S14A and Olig2-3A [S10A/S13A/S14A]). MemCode staining was used as a loading control. Statistical analyses: unpaired t-tests, Mann–Whitney tests, or one-way ANOVA with Sidak’s post hoc test. *p < 0.05; **p < 0.01; ***p < 0.001. Data are presented as mean ± SEM.

